# AlgPred3: Prediction of Allergenic Peptides and Identification of Allergen-Specific Sequence Motifs

**DOI:** 10.64898/2026.11.30.770270

**Authors:** Nishant Kumar, Naman Kumar Mehta, Pankaj Kumar, Nisha Bajiya, Anand Singh Rathore, Gajendra P. S. Raghava

**Affiliations:** Department of Computational Biology, Indraprastha Institute of Information Technology, Okhla Phase 3, New Delhi-110020, India

**Keywords:** Allergen peptide prediction, Machine learning, Protein language models, Feature selection, Quantum machine learning, Epitope prediction

## Abstract

Despite their therapeutic potential, many peptide candidates fail during clinical development due to unforeseen immunogenicity and allergenicity, leading to substantial losses in time and resources. While several computational tools exist for predicting protein allergenicity, primarily within the context of food safety, there is a critical lack of methods optimized specifically for shorter peptide sequences. Here, we present a method specifically developed for predicting allergenicity of peptides. In this study, we introduce a specialized framework designed to address this gap. We curated a robust dataset comprising 3,694 experimentally validated allergenic peptides (predominantly IgE epitopes) and an equivalent number of non-allergenic peptides. Our preliminary benchmarks demonstrate that existing protein-centric methods underperform when applied on allergenic peptides. We employed state-of-the-art approaches, including machine learning, protein language models, and exploratory quantum support vector machines, along with similarity-based methods such as BLAST and motif discovery using MEME/MAST. The best-performing model, based on an Extra Trees classifier with SVC-L1 feature selection, achieved an AUROC of 0.81 and MCC of 0.44 on the independent validation dataset. To facilitate the scientific community, we have developed a web server and standalone software for prediction, design, and scanning of allergenic peptides. (https://webs.iiitd.edu.in/raghava/algpred3/).

**Highlights:**

- A method for predicting allergenic peptides
- Dataset contain 3694 experimentally validated allergenic peptides
- Both alignment-based and alignment-free approaches have been implemented
- Models developed using machine learning, deep learning techniques
- A web server and standalone software AlgPred3 has been developed

**Author’s Biography:**

1. Nishant Kumar is currently working as Ph.D. in Computational biology from Department of Computational Biology, Indraprastha Institute of Information Technology, New Delhi, India
2. Naman Kumar Mehta is currently working as Ph.D. in Computational biology from Department of Computational Biology, Indraprastha Institute of Information Technology, New Delhi, India
3. Pankaj Kumar is currently working as Ph.D. in Computational biology from Department of Computational Biology, Indraprastha Institute of Information Technology, New Delhi, India
4. Nisha Bajiya is currently working as Ph.D. in Computational biology from Department of Computational Biology, Indraprastha Institute of Information Technology, New Delhi, India
5. Anand Singh Rathore is currently working as Ph.D. in Computational biology from Department of Computational Biology, Indraprastha Institute of Information Technology, New Delhi, India
6. Gajendra P. S. Raghava is currently working as a Professor in the Department of Computational Biology, Indraprastha Institute of Information Technology, New Delhi, India.

## 1. Introduction

According to the World Health Organization (WHO), food allergens are defined as substances, primarily proteins that trigger abnormal immune responses in susceptible individuals. Such immune responses form the basis of allergic diseases, which represent a major global health concern, affecting approximately 20-30% of the world’s population, with increasing complexity and severity among both children and adults (Alska et al., 2025; Hjern, 2006; n.d.). These conditions comprises a group of immune-mediated inflammatory disorders, including asthma, rhinitis, atopic dermatitis, and food allergies, that arise from hypersensitivity of the immune system to otherwise harmless environmental substances (Miescher and Vogel, 2002). In recent years, their incidence has risen significantly, largely driven by environmental changes, leading to complex clinical manifestations and a high risk of recurrence (Liu et al., 2023; Wang et al., 2023). The term “*allergy*” was first introduced by Clemens von Pirquet in 1906, refers to hypersensitivity reactions triggered by allergens, typically proteins molecules derived from environmental, dietary, or chemical sources (Basith et al., 2024; Galli et al., 2008; Rapaport, 1973). Allergens are broadly classified into IgE-mediated and non-IgE-mediated types, with IgE-mediated (Type 1) hypersensitivity being the most prevalent. Upon re-exposure, IgE-bound mast cells and basophils release inflammatory mediators, leading to clinical manifestations ranging from mild symptoms to anaphylaxis (Cardona et al., 2020; Durham and Shamji, 2023). Allergic disorders are particularly prevalent in developed countries, affecting a subsequential proportion of the population (Ng and Boersma, 2023; Traidl-Hoffmann et al., 2024). The allergic response progress through early, late and chronic phases (Galli et al., 2008). Despite advances in symptomatic treatments, long-term management remains limited, underscoring the need for accurate allergen identification, especially in the context of genetically modified proteins used in food, therapeutics, and vaccines (Syed et al., 2013; Verhoeckx et al., 2015). These allergenic proteins are typically identified using experimental approaches including immunological and biochemical assays such as IgE-binding assays, skin prick tests, ELISA, basophil activation tests, and oral food challenges, which remain the gold standard for allergen validation (Ansotegui et al., 2020; Tuppo et al., 2022). While highly reliable, these methods are labor-intensive, time-consuming, and not scalable to the rapidly expanding volume of protein sequence data generated in the post-genomic era (Agamah et al., 2020; Kimber et al., 2003; Ladics and Selgrade, 2009; Marzano et al., 2020).

Protein allergenicity is influenced by several factors, including sequence composition, structural stability, physicochemical properties, immune interactions involving T-cells and B-cells, and IgE antibodies (Huby et al., 2000; Nguyen et al., 2022). Importantly, immune recognition is primarily mediated through specific regions within proteins known as allergenic epitopes, which are often short peptide segments responsible for triggering immune responses. Therefore, identifying allergenic peptides may assist in understanding immune mechanisms and support computational prioritization strategies for hypoallergenic design, and therapeutics research. To address these limitations, Food and Agriculture Organization (FAO) and WHO established guidelines based on sequence homology such as identifying short identical peptide stretches of 6-8 consecutive amino acids or significant sequence similarity to known allergens (“DSpace,” n.d.; Stadler and Stadler, 2003). Consequently, numerous computational methods based on machine learning (ML) have been developed (Supplementary Table S1) including AlgPred (Saha and Raghava, 2006), AllerTool (Zhang et al., 2007), AllerHunter (Muh et al., 2009), PREAL (Wang et al., 2013), AllergenFP (Dimitrov et al., 2014b), AllerCatPro (Maurer-Stroh et al., 2019), AllerCatPro 2.0 (Nguyen et al., 2022), AllerTOP v.2 (Dimitrov et al., 2014a), AlgPred 2.0 (Sharma et al., 2021b), and iAller (Liu et al., 2023) employing classifiers such as RF, KNN, XGBoost, and SVM. More recently, deep learning (DL)-based approaches, including DeepAlgPro (He et al., 2023), AllergenAI (Yang et al., 2024), ALLERDET (Garcia-Moreno and Gutiérrez-Naranjo, 2022), and ProALL-D (Shanthappa and Kumar, 2022), have demonstrated improved predictive performance, while ensemble methods such as SEP-AlgPro (Basith et al., 2024) further enhance accuracy at increased computational cost. These tools have accelerated allergen identification in food safety, and biomedical applications (Banik et al., 2022; Dey et al., 2022; Garcia-Moreno and Gutiérrez-Naranjo, 2022; Raza et al., 2022). Despite these advances, many methods suffer from limited independent validation, and imbalanced predictive performance. Most existing allergen prediction methods are designed for whole-protein classification and primarily rely on whole protein sequences. However allergenic immune recognition is often mediated by specific short peptide regions or IgE-reactive epitopes within proteins. Therefore, peptide-level allergen prediction represents a distinct computational problem that requires the identification of short peptide regions rather than the overall protein. This is particularly important for application involving peptide therapeutics, epitope focused allergen analysis (Krause et al., 2020). Recent advances in protein language models (PLMs), offer new opportunities to capture complex sequence patterns for allergen prediction (Du et al., 2024; Wong et al., 2025), as demonstrated by methods such as PreAlgPro (Zhang and Liu, 2024). However, their application in peptide-level allergen prediction and integration with traditional feature-based approaches remains limited. To address these challenges, we developed AlgPred3, a computational framework for allergenic peptide prediction. The method integrates multiple feature representations, including composition-based descriptors, binary profiles, and embeddings derived from protein language models, combined with advanced feature selection strategies. In addition to classical machine learning and protein language model approaches, we performed an exploratory evaluation of quantum support vector machines (QSVMs). The resulting framework enables the prediction of allergenic peptides and has been implemented as a user-friendly web server (https://webs.iiitd.edu.in/raghava/algpred3/) that aims to provide a computational framework for computational screening and prioritizing of potentially allergenic peptides for further experimental investigation in food safety, therapeutic design, and vaccine-related studies.

## 2. Materials and Methods

### 2.1 Workflow of the study

The completed outline, initiating the dataset creation to model development and web server implementation, is depicted in Figure 1.

**Figure 1.**
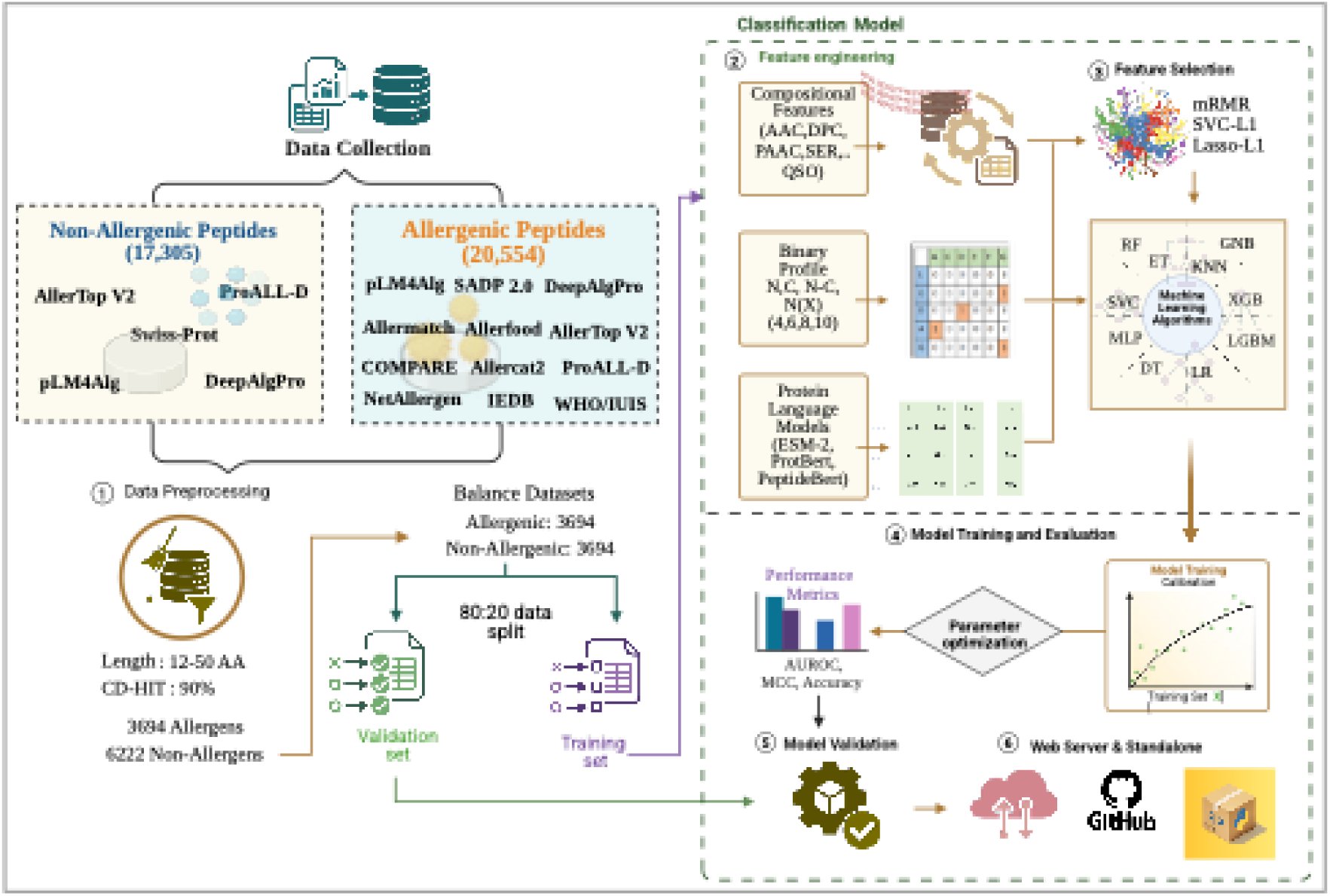
Schematic overview of the AlgPred3 framework, illustrating dataset collection and curation, redundancy reduction, feature generation, model development, validation, and webserver implementation for allergenic peptide prediction.

**Figure 2.**
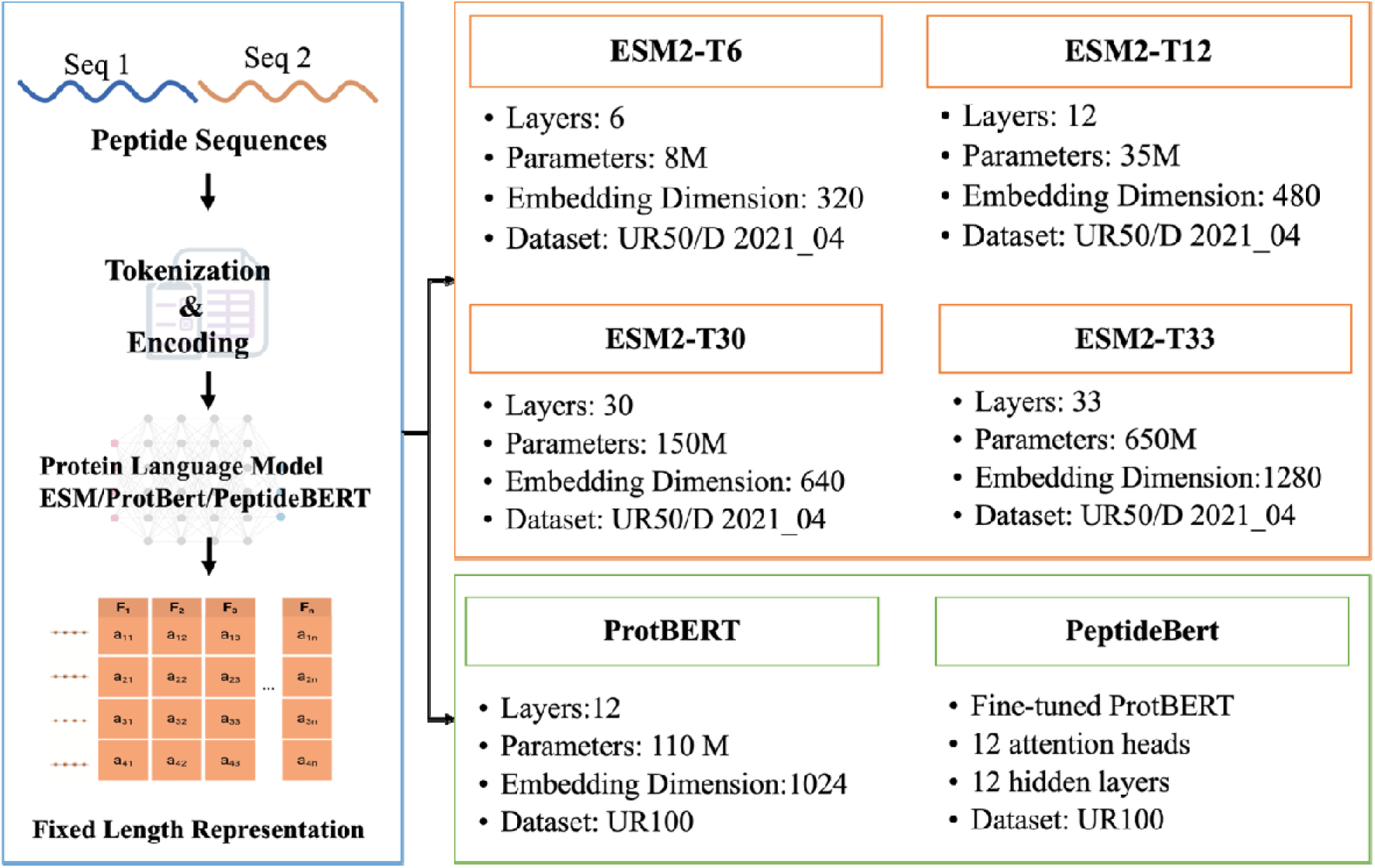
Different protein language models used in this study including parameters

### 2.1. Dataset Compilation

In this study, we created a balanced and non-redundant dataset of 3,694 allergenic peptides and 3,694 non-allergenic peptides using a step-by-step curation process.

#### 2.2.1 Allergenic Peptides

The allergenic peptide dataset was compiled from multiple publicly available resources, including IgE epitopes/peptides from IEDB (17,284), allergenic peptides from SADP 2.0 (210), Allermatch (33), Allerfood (3), together with peptides from prediction methods such as pLM4Alg (1,816), Compare (631), DeepAlgPro (217), AllerTOP v.2 (149), ProALL-D (134), AllerCatPro 2.0 (36), and NetAllergen (3). Allergenic peptides were extracted from the IEDB database by applying specific filtering criteria to ensure the selection of experimentally validated allergenic epitopes. Initially, the disease category was set to “Allergic host,” and only “Linear peptides” were selected as the epitope structure, in addition, only epitopes with positive assays were considered. The corresponding epitope sequences were downloaded from IEDB and antibody assay data were filtered to retain only IgE-related assays. All collected entries were first merged, followed by peptide length filtering (12 to <50 residues), and redundancy reduction using CD-HIT at 90% sequence identity, yielding a final dataset of 3,694 non-redundant allergenic peptides. The complete source-wise record counts for the final dataset are provided in Table 1. The peptide length range of 12 to <50 residues was selected to focus on short allergenic peptide regions while excluding extremely short fragments with limited sequence information and longer protein-like sequences.

**Table 1.** The complete number of allergenic and non-allergenic peptides extracted from different sources.

| **Allergenic peptides** |  |  |
| **Source** | **Initial Dataset** | **Final Dataset** |
|---|---|---|
| IEDB | 17284 | 2680 |
| pLM4Alg | 1816 | 451 |
| COMPARE | 631 | 401 |
| DeepAlgPro | 217 | 13 |
| SADP 2.0 | 210 | 34 |
| AllerTOP v.2 | 149 | 67 |
| ProALL-D | 134 | 0 |
| WHO/IUIS | 38 | 0 |
| AllerCat2 | 36 | 18 |
| Allermatch | 33 | 26 |
| AllerFood | 3 | 2 |
| NetAllergen | 3 | 2 |
| **Non-allergenic Peptides** |  |  |
| **Source** | **Initial Dataset** | **Final Dataset** |
| IEDB | 7977 | 1189 |
| Swiss-Prot | 7219 | 2278 |
| pLM4Alg | 1816 | 155 |
| AllerTOP v.2 | 173 | 45 |
| ProALL-D | 120 | 27 |

#### 2.2.2 Non-allergenic Peptides

The negative dataset was compiled from multiple publicly available resources. Peptides were collected from Swiss-Prot proteins excluding entries annotated with the keyword “Allergen [KW-0020]” (7,219 peptides), experimentally validated negative assay epitopes from IEDB (7,977), and a non-allergen dataset used in previous studies such as AllerTop v.2 (173), pLM4Alg (1,816), and ProALL-D (120). In addition, sequences containing terms such as ‘allergen’, ‘allergic’, or ‘allergy’ in their annotations or descriptions were excluded to minimize inclusion of known allergenic entries (Dimitrov et al., 2014a). A peptide was considered part of the negative class if it lacked known evidence of IgE-mediated allergenic activity or was experimentally reported as a negative epitope in immunological assays. We acknowledge that absence of allergen annotation in Swiss-Prot dataset does not necessarily imply definitive biological non-allergenicity. Therefore, the negative dataset represents peptides without currently known allergenic evidence rather than experimentally validated universally non-allergenic peptides. After merging all sources, peptides with length ranging from 12 to <50 residues were retained, redundancy was reduced using CD-HIT at 90% sequence identity. Following the redundancy removal, the number of experimentally validated non-allergenic peptides obtained from IEDB alone was insufficient to construct a balanced dataset. Therefore, additionally non-allergenic peptides were incorporated from other publicly available sources, including Swiss-Prot and previously published allergen prediction studies. Finally, a balanced dataset of 3,694 non-allergenic peptides was generated by randomly selecting non-allergen peptides matching the size of the positive dataset. The composition of the final negative dataset by source and evidence type is given in Table 1. The length distribution of peptides is provided in Supplementary Figure S1.

#### 2.2.3 Data Splitting: Training and Independent Validation Dataset

In this study, redundancy reduction was performed in two stages prior to dataset splitting. First, CD-HIT at a 90% sequence identity was performed separately within the allergenic and non-allergenic datasets. Second, a direct sequence-level comparison was performed between the two datasets to identify any peptide present in both classes and confirmed that there is no sequence shared between them. Both the steps were completed before the dataset was partitioned into training and validation sets using an 80:20 ratio similarly done in previous studies (Chen et al., 2021; Xu et al., 2024). A total of 80% of the dataset (5910 peptides) was randomly selected for model training and hyperparameter optimization, while the remaining 20% (1,478 peptides) was reserved as an independent validation dataset for unbiased evaluation of our model’s predictive performance.

### 2.3 Composition analysis

To investigate amino acid preferences in allergen and non-allergen peptides, we computed the amino acid composition (AAC) for each sequence in both datasets, calculated using the composition-based module of Pfeature (Dhall et al., 2024; Pande et al., 2023), which represents each peptide as a 20-dimensional feature vector corresponding to the fractional abundance of individual amino acids. The composition of each amino acid residue was calculated as:

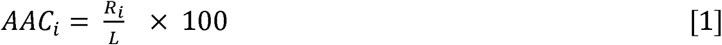

*where AAC_i_ denotes the percentage composition of amino acid i, R_i_ represents the number of residues of type i, and L is the total length of the peptide sequence*.

### 2.4 Positional Analysis

The amino acid composition analysis captures overall residue preference in allergen and non-allergen datasets but it does not account for positional preferences within peptide sequences. To address this limitation, we performed positional analysis using the two-sample logo (TSL) approach (Dhall et al., 2024; Vacic et al., 2006). As TSL requires fixed-length input sequences, peptides of variable lengths were standardized. Given that the minimum peptide length in the dataset was 12, we extracted the first 12 residues from the N-terminus and the last 12 residues from the C-terminus of each peptide. The C-terminal segment was reversed (C → N orientation) and concatenated with the N-terminal segment to generate a fixed-length sequence of 24 residues, which was used as input for TSL analysis (Dhall et al., 2024). For example, for the peptide sequence LYAEERYPILPEYLQCVK, the N-terminal segment (positions 1-12) is LYAEERYPILPE, and the C-terminal segment (positions 7-18) is YPILPEYLQCVK. Reversing the C-terminal segment yields KVCQLYEPLIPY. The final fixed-length sequence is obtained by concatenation: LYAEERYPILPEKVCQLYEPLIPY.

### 2.5 Motif Identification

In this study, we scanned the exclusive conserved patterns in allergens and non-allergens using the tool MEME suite that include MEME and MAST. (Bailey et al., 2015; Vens et al., 2011). These tools are widely used for de novo motif discovery and identification of sequence patterns that can distinguish between allergens and non-allergens. Additionally, we also use MERCI (Vens et al., 2011), which identifies motifs that are differentially enriched between two classes of sequences by detecting class-specific patterns from allergen and non-allergen datasets. Motifs obtained from both approaches were extracted from the training dataset and subsequently evaluated across independent validation datasets to assess their occurrence and discriminatory potential. The combined use of MEME-MAST and MERCI enabled comprehensive identification of conserved and class-specific sequence motifs associated with allergenic and non-allergenic peptides.

### 2.6 Similarity Search Approach

Similarity search is a widely adopted strategy for functional annotation of proteins and peptides, as homologous sequences often share related biological roles. BLAST-based methods have therefore been extensively used in computational biology to annotate protein sequences (Kaur et al., 2020). In order to classify query sequences by searching them against a curated reference database, we implemented a similarity search module in this study using pBLAST (BLAST+ version 2.7.1) (Camacho et al., 2009) with the default parameters (scoring matrix = PAM30; word size = 2; window size = 15; gap open = 9; gap extend = 1; and threshold = 16) (Pearson, 2013). A training dataset was used to build a target BLAST database for performing a blastp search, and the query sequences (typically from the independent validation dataset) were searched against this database at different E-values cutoffs. Each query sequence has been assigned to a class based on the annotation of its aligned hit(s) on the basis of top-hit approach.

### 2.7 Feature generation

To develop prediction models capable of discriminating between allergen and non-allergen peptides, protein sequences were transformed into numerical feature vectors. For this purpose, we utilized the composition module of Pfeature to compute a diverse set of sequence-derived descriptors. These included multiple composition-based features, such as Amino acid composition (AAC), Amphiphilic pseudo amino acid composition (APAAC), Bond composition (BTC), Atomic composition (ATC), Composition-enhanced transition distribution (CeTD), Distance distribution of residue (DDOR), Dipeptide composition (DPC), Pseudo amino acid composition (PAAC), Physico-chemical properties composition (PCP), Quasi-sequence order (QSO), Residue repeat Information (RRI), Sequence order coupling number (SOC), Shannon entropy of residues (SER), Shannon entropy of physico-chemical properties (SPC), Conjoint triad calculation of the descriptors (CTC), and Shannon entropy of protein (SEP), along with their combined feature representation, the number of features computed by each descriptor is detailed in Supplementary Table S2.

#### 2.7.1 Binary Profile Patterns

In addition to composition-based features, binary profile-based feature sets were generated using residue windows of varying lengths (4, 6, 8, 10, and 12). Four types of binary profiles were constructed: (i) N-terminal profiles (N), (ii) C-terminal profiles (C), (iii) combined N- and C-terminal profiles (N-C), and (iv) fixed-length representations, where a dummy residue ‘X’ was appended at the C-terminus to standardize peptide lengths (up to 50 residues). These features were used to develop classification models for allergen peptide prediction (Dhall et al., 2024; Pande et al., 2023). Each amino acid was encoded as a 21-dimensional one-hot vector, where the first 20 dimensions represent the standard amino acids and the 21^st^ dimension represents the dummy residue ‘X’ used for padding in the fixed-length representation. Thus, a peptide segment of length W is represented by a feature vector of dimension 21 × W (See Supplementary Table S3). Binary profile representations have been widely employed in sequence-based prediction methods due to their ability to effectively capture positional information of residues (Ansari and Raghava, 2010; Xiao et al., 2009, 2006).

#### 2.7.2 Feature fusion and selection

In biomolecule sequence analysis, reliance on single feature representations often results in incomplete sequence information and suboptimal predictive performance (Liu et al., 2023). To address this limitation, different types of composition-based features were integrated to capture complementary sequence properties (Liu et al., 2023). However, such feature fusion typically produces high-dimensional and redundant feature spaces, which adversely affect model performance (Ao et al., 2023; Yan et al., 2019; Zhang et al., 2022). The selection of feature is an essential preprocessing step that aims to select the most informative features while removing redundant ones, resulting in improved model accuracy and enhanced interpretability (Radovic et al., 2017). In this study, we employed three feature selection approaches-mRMR, SVC-L1, and Lasso-L1, to identify the most relevant features and reduce dimensionality.

The mRMR method is a feature selection technique that selects features highly correlated with the target variable while minimizing correlation among the features themselves. It ranks features based on the minimal-redundancy and maximal-relevance criterion, which is derived from mutual information (Radovic et al., 2017). The SVC-L1 method selects features by retaining only those with non-zero coefficients while applying L1 regularization to reduce data dimensionality (Bhalla et al., 2019). It primarily relies on regularization and the loss function, where the L1 penalty encourages sparsity by selecting a subset of important features. An important parameter in this method is the regularization parameter “C,” which controls the number of selected features; smaller values of “C” result in fewer features being retained (Kumar et al., 2021). In this study, the default value of C = 0.01 was used. Feature selection using Lasso (L1) regularization has recently gained considerable attention due to its simplicity and effectiveness, with several extensions of the original method being proposed (Xu et al., 2010; Zou and Hastie, 2005). L1 regularization, commonly referred to as Lasso (Tibshirani, 1996) is widely used to eliminate redundant and irrelevant features. Notably, even a small regularization parameter (λ1 = 0.001) can significantly reduce the number of features, often by more than an order of magnitude (Demir-Kavuk et al., 2011).

### 2.8 Machine learning based model development

In this study, multiple machine learning (ML) algorithms were employed to classify allergen and non-allergen peptides, including Logistic Regression (LR) (Tolles and Meurer, 2016), k-nearest neighbors (KNN) (Mucherino et al., 2009), Decision Tree (DT) (Fürnkranz, 2017), Gaussian Naive Bayes (GNB) (Zhang, 2005), XGBoost (XGB) (Chen and Guestrin, 2016), Support Vector Classifier (SVC) (Zhang et al., 2013), Extra Trees (ET), Light Gradient Boosting Machine (LGBM), and Random Forest (RF) (Geurts et al., 2006; Sharma et al., 2021a). All models were trained on the training dataset and evaluated on an independent validation dataset. Hyperparameter optimization was performed using a grid search strategy to identify the optimal parameter settings for each classifier (Dhall et al., 2024).

### 2.9 Model’s evaluation (Cross-validation)

For robust model evaluation, the dataset was partitioned using an 80:20 split into training dataset and independent validation dataset, consistent with standard practices (Dhall et al., 2021; Saha and Raghava, 2006). The training dataset was further divided in a 4:1 ratio for internal training and testing. Model performance was assessed using five-fold cross-validation (CV) on the training data (Liu et al., 2023). In this approach, the training dataset were divided into five equal subsets, where four subsets were used for training fold and the remaining subset for testing fold. This process was repeated five times, ensuring that each subset was used once for validation fold, thereby providing a reliable estimate of model performance (Sharma et al., 2021a).

### 2.10 Hyperparameter Optimization

To optimize classifier performance, hyperparameter tuning was performed using grid search implemented in the scikit-learn library. This procedure was applied across multiple models, including DT, ET, GNB, KNN, LGBM, LR, RF, SVC, MLP, and XGB. For each classifier, a model-specific parameter grid was defined, and all combinations were evaluated using five-fold stratified cross-validation. Model performance was assessed based on the Area Under the Receiver Operating Characteristic Curve (AUROC), and the optimal hyperparameters were selected accordingly. Additionally, parameter settings were adjusted to maintain a balance between sensitivity and specificity (Dhall et al., 2024).

### 2.11 Evaluation parameters

Model performance was evaluated using standard metrics, including both threshold-dependent and threshold-independent measures. Sensitivity, Specificity, Accuracy, and Matthew’s correlation coefficient (MCC) were used as threshold-dependent metrics, while the AUROC was employed as a threshold-independent measure. These metrics are widely used and well-established for assessing classification performance (Kumar et al., 2018; Saha and Raghava, 2006).

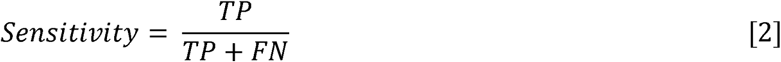

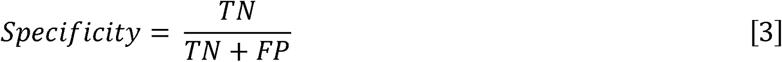

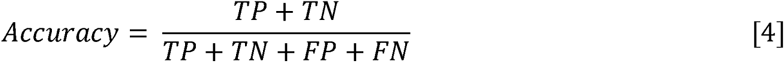

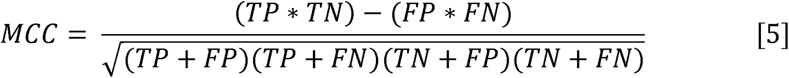

*Where TP, TN, FP, and FN stand for the number of true positives, true negatives, false positives, and false negatives, respectively*.

### 2.12 Large Language Models as classifiers

Protein language models (PLMs) based on natural language processing (NLP) have shown strong performance in a variety of protein analysis tasks. We used the latest transformer-based models in this study, such as ESM-2, ProtBERT, and PeptideBERT. The large-scale transformer model ESM-2, created by Meta AI, was trained on substantial protein sequence datasets, allowing for the efficient capture of evolutionary and functional patterns. ProtBERT is a protein-specific adaptation of the BERT architecture, pre-trained using self-supervised learning on large-scale protein corpora (Elnaggar et al., 2022; Liu and Tian, 2023; Zhang et al., 2024), while PeptideBERT builds upon ProtBERT with a transformer architecture comprising 12 attention heads and 12 hidden layers (Guntuboina et al., 2023). We evaluated multiple variants of the ESM-2 model, including esm2-t33, esm2-t30, esm2-t12, and esm2-t6, which differ in model size and depth but consistently demonstrate strong performance in protein representation learning (Lin et al., 2022). For model adaptation, sequences were tokenized and used as input for fine-tuning. ProtBERT was fine-tuned for 3 and 5 epochs using the AdamW optimizer, while ESM-based models were trained using the esmForSequenceClassification framework to enhance classification of allergen and non-allergen peptides (Rathore et al., 2025; Sun et al., 2025).

### 2.13 Protein language model embeddings

To represent protein sequences, we used protein language models (PLMs), specifically ESM-2 and ProtBERT, in two distinct strategies. ESM-2 is a transformer-based model trained on large-scale protein datasets such as UniRef50 and UniRef90, leveraging multiple self-attention layers and feedforward neural networks to capture sequence context and evolutionary information. ProtBERT, trained on UniRef100, treats amino acids as tokens and applies masked language modeling on large-scale protein corpora (Al-Shameri et al., 2025). For a protein sequence of length (n), these models generate high-dimensional, context-aware embeddings represented as an (n*d) matrix, where each row corresponds to the embedding of an individual residue. We utilized multiple ESM-2 checkpoints (e.g., esm2-t33, esm2-t30, esm2-t12, esm2-t6), available via Hugging Face (Wolf et al., 2019), which differ in model size and computational requirements (Rathore et al., 2025). Although larger models (e.g., ESM-2 3B or 15B) offer improved representation capacity, they require substantial computational resources and are less practical for large-scale experiments. In the first strategy these PLMs, were fine-tuned end-to-end on our training dataset for the allergenic peptide classification, using the ESM-2 variants and ProtBERT, and the fine-tuned models were directly used as classifiers. In the second strategy, fixed-dimensional sequence-level embeddings were extracted by passing each peptide through the fine-tuned PLM (without further parameter update) and averaging the per-residue embeddings, which were then used as input features for developing different prediction models.

### 2.14 Quantum SVM

In the past, quantum machine learning (QML), mainly quantum support vector machines (QSVMs), has emerged as a promising alternative to classical machine learning (CML) approaches, offering new paradigms for model construction and potential performance improvements. The QSVM was implemented using the PennyLane library within a Python 3.10 environment, which supports quantum machine learning through automatic differentiation and seamless integration with quantum simulators and hardware (Bergholm et al., 2018; Du et al., 2025; Rathore et al., 2025; Tijare et al., 2025). In this study, we performed an exploratory evaluation of QSVM to investigate the potential applicability of emerging quantum machine learning techniques for allergenic peptide prediction, motivated by recent benchmarking studies comparing QSVM and classical machine learning approaches in protein prediction tasks (Tijare et al., 2025). We conducted a comparative analysis between QSVM and classical machine learning models, including support vector classifiers (SVC) and random forest (RF), using the AAC feature dataset. To assess the impact of quantum feature spaces on classification performance, QSVM models were evaluated with varying numbers of qubits (6, 10, and 14).

### 2.15 Webserver

A web server, AlgPred3 (https://webs.iiitd.edu.in/raghava/algpred3/), was developed to predict allergenic and non-allergenic epitopes. The server architecture includes both front-end and back-end components implemented using HTML5, Java, CSS3, and PHP. It is designed to be compatible with a wide range of devices, including mobile phones, tablets, iMacs, and desktop systems. The platform provides key functionalities through modules such as prediction, design, motif, blast, and protein scan.

## 3. Results

### 3.1 Compositional Analysis

We analysed the average amino acid composition of allergens and non-allergens (Figure 3). Significant compositional differences (p < 0.05) were observed for several residues, including Alanine (A), Cysteine (C), Glutamate (E), Glycine (G), Isoleucine (I), Lysine (K), Leucine (L), Proline (P), Glutamine (Q), Arginine (R), Threonine (T), Valine (V), Tryptophan (W), and Tyrosine (Y). Among these, residues such as A, C, G, I, K, L, M, T, V, and W were more abundant in non-allergenic peptides, whereas E, P, R and Q were enriched in allergenic peptides. The most pronounced statistical differences were detected for Q (p = 1.6 × 10^-92^), P (p = 3.0 × 10^-20^), and E (p = 3.0 × 10^-28^), suggesting that these amino acids may contribute strongly to discriminating allergenic from non-allergenic peptides. In contrast, amino acids such as Aspartate (D), Phenylalanine (F), Histidine (H), Asparagine (N), Serine (S), and Tyrosine (Y) showed no significant differences (p > 0.05) between the two groups, indicating that their abundance remains relatively comparable between allergenic and non-allergenic peptides. The notable enrichment of glutamine (Q) in allergenic peptides (p = 1.6 × 10 ²) is consistent with the well-characterised role of glutamine- and proline-rich repeats in cereal prolamins, including the gliadins and glutenins of wheat, secalins of rye, and hordeins of barley, which are among the most extensively studied food allergen families and are implicated in wheat allergy (Scherf et al., 2016). These storage proteins contain extensive repetitive domains rich in glutamine and proline that are characteristic features of the broader prolamin superfamily, one of the most widespread protein superfamilies among plant-derived food allergens (Breiteneder and Radauer, 2004; Shewry and Halford, 2002). The high frequency of glutamine (Q) in allergenic peptides is probably not just a random characteristic of the dataset. Instead, it may occur because many allergens belong to particular protein families (such as cereal prolamins) that naturally contain glutamine-rich regions, and these proteins are more likely to trigger immune responses.

**Figure 3.**
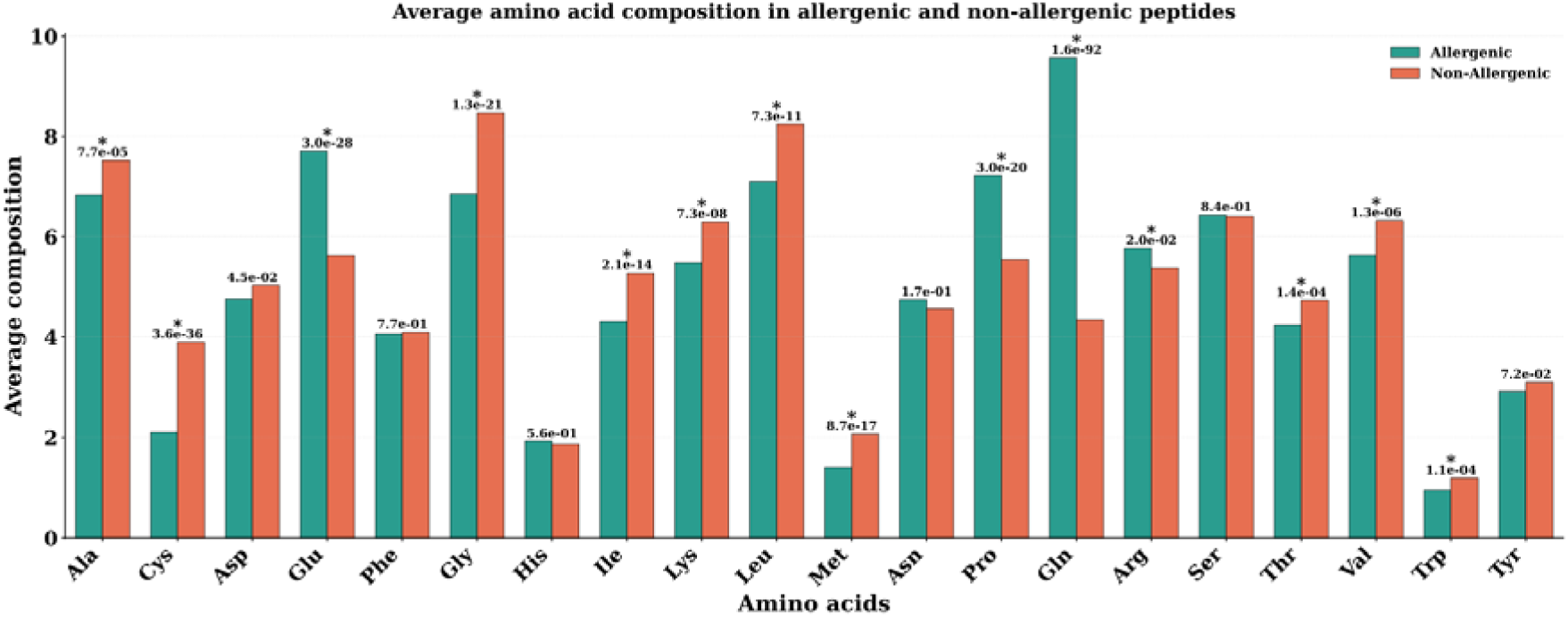
The amino acid composition comparison of allergenic, and non-allergenic peptides

We analysed the average amino acid composition of allergen proteins and allergen peptides (Figure 4). Significant compositional differences (p < 0.05) were observed for several residues, including Alanine (A), Cysteine (C), Aspartate (D), Glutamate (E), Glycine (G), Histidine (H), Isoleucine (I), Lysine (K), Leucine (L), Methionine (M), Proline (P), Glutamine (Q), Arginine (R), Serine (S), Threonine (T), Valine (V), Tryptophan (W), and Tyrosine (Y). Among these, residues such as Glu, Pro, and Gln were found to be more abundant in allergen peptides, whereas A, D, G, I, K, L, M, S, T, and V appeared relatively higher in allergen proteins. The most pronounced statistical differences were observed for Q (p = 1.7e-85), P (p = 1.6e-36), and E (p = 2.9e-14), indicating that these residues are strongly enriched in peptides and may play an important role in epitope-level allergenicity

**Figure 4.**
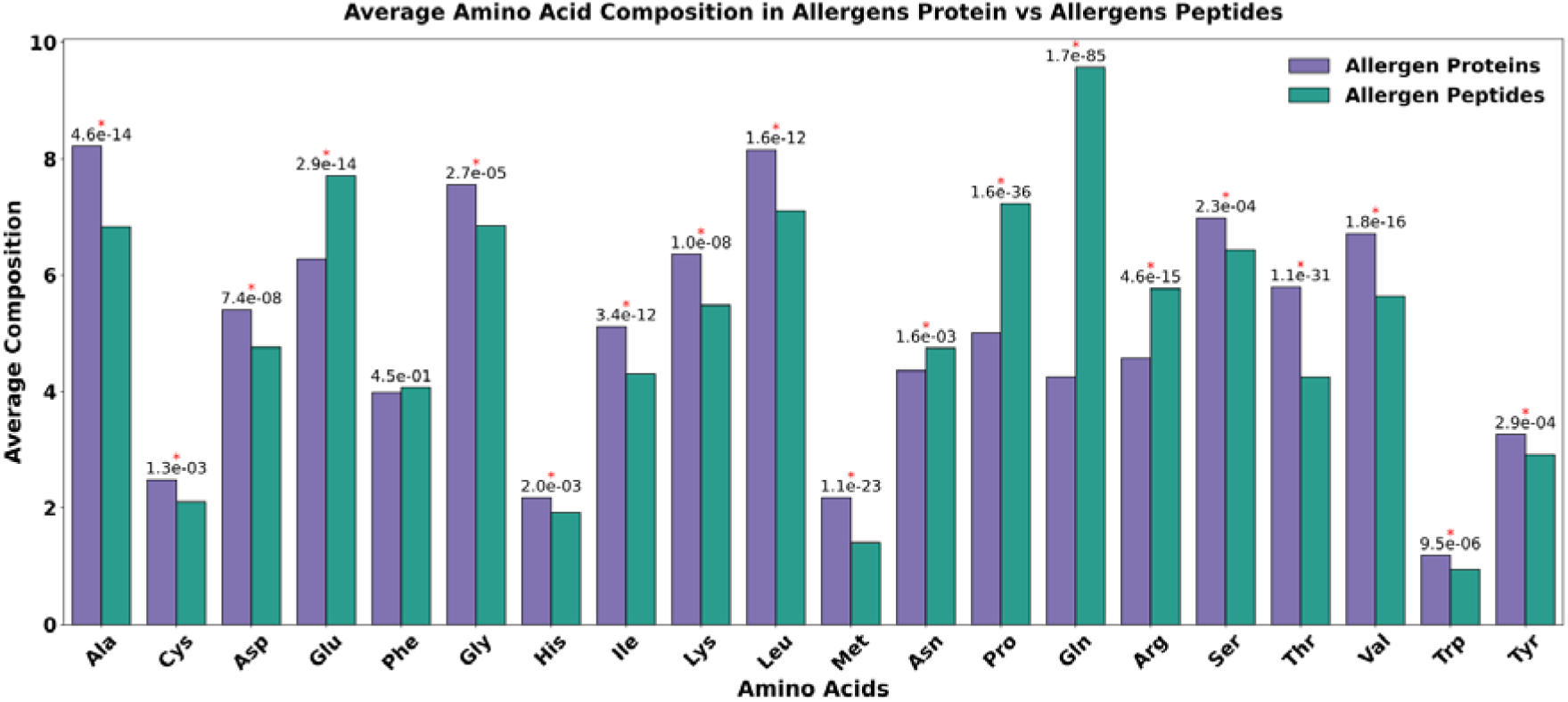
The amino acid composition comparison of allergen proteins, allergen peptides

### 3.2 Positional Analysis

The positional frequency of all 20 standard amino acids at both termini of peptides was analyzed. It was observed that particular types of residues are preferred over others in allergens. To visualize positional enrichment, sequence logos were generated using the two-sample logo (TSL) method. In the resulting profiles, the first twelve positions correspond to the N-terminal region, while the last twelve positions represent the C-terminal region. Notably, glutamine (Q) was consistently enriched across most positions (Figure 5), with proline (P), arginine (R), and glutamic acid (E) also showing significant enrichment in allergenic peptides.

**Figure 5.**
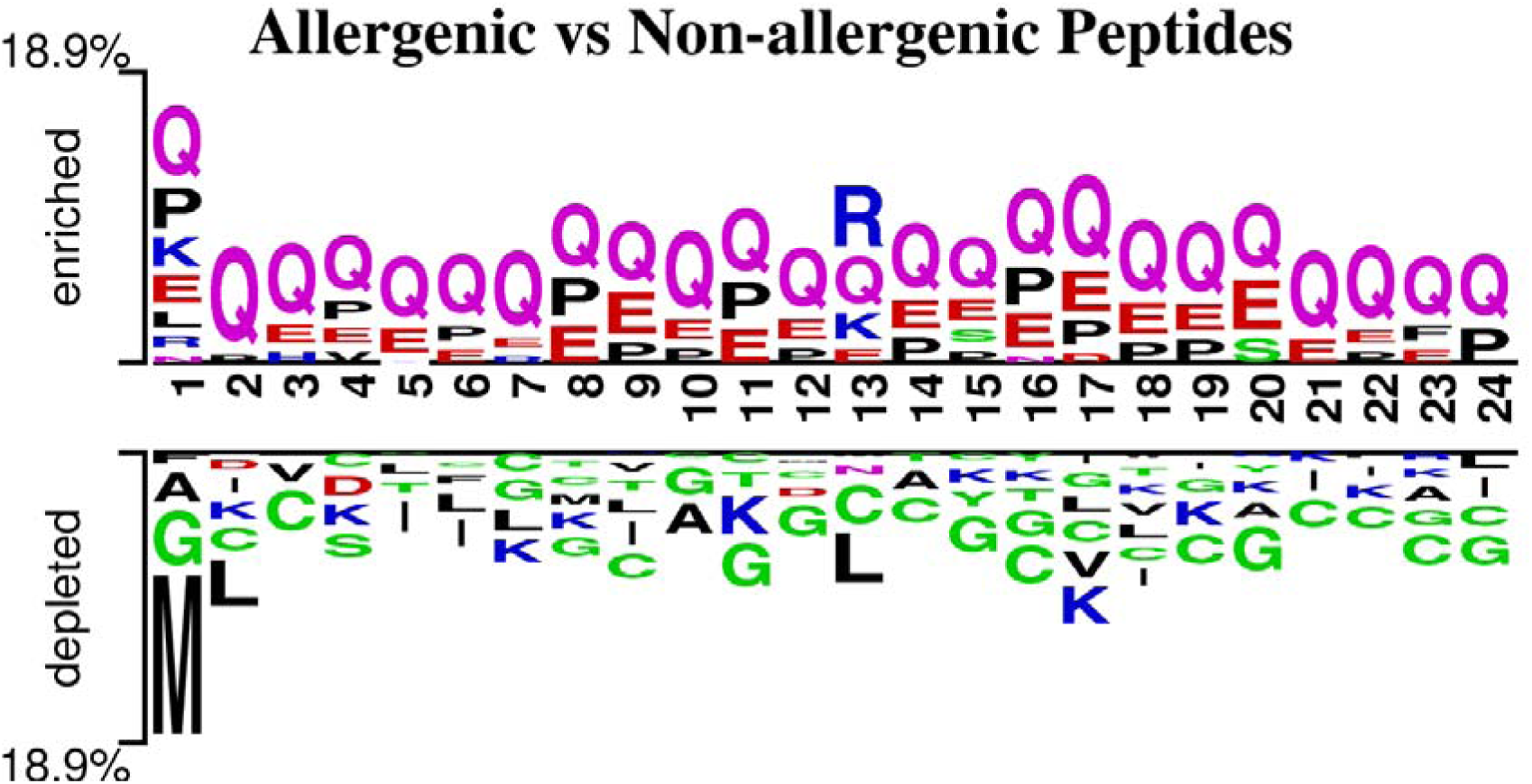
Two-sample logo illustrating positional residue preferences in allergenic and non-allergenic peptides. The first twelve positions correspond to the N-terminal region, while the last twelve positions represent the C-terminal region of the peptides.

### 3.3 Preliminary ML results

To identify optimal feature extraction strategies and classification models while minimizing experimental complexity, a preliminary analysis was performed on the dataset. In this study, 16 types of features were evaluated for building classification models. The performance of these feature sets across multiple classifiers is summarized in Figure 6, while detailed evaluation metrics, including sensitivity, specificity, accuracy, MCC, AUROC, and F1-score, are presented in Supplementary Table S4. Among the evaluated features, dipeptide composition (DPC) achieved the best performance, with a maximum AUROC of 0.80 on the independent validation dataset. Notably, Random Forest (RF) consistently demonstrated superior performance compared to other classifiers.

**Figure 6.**
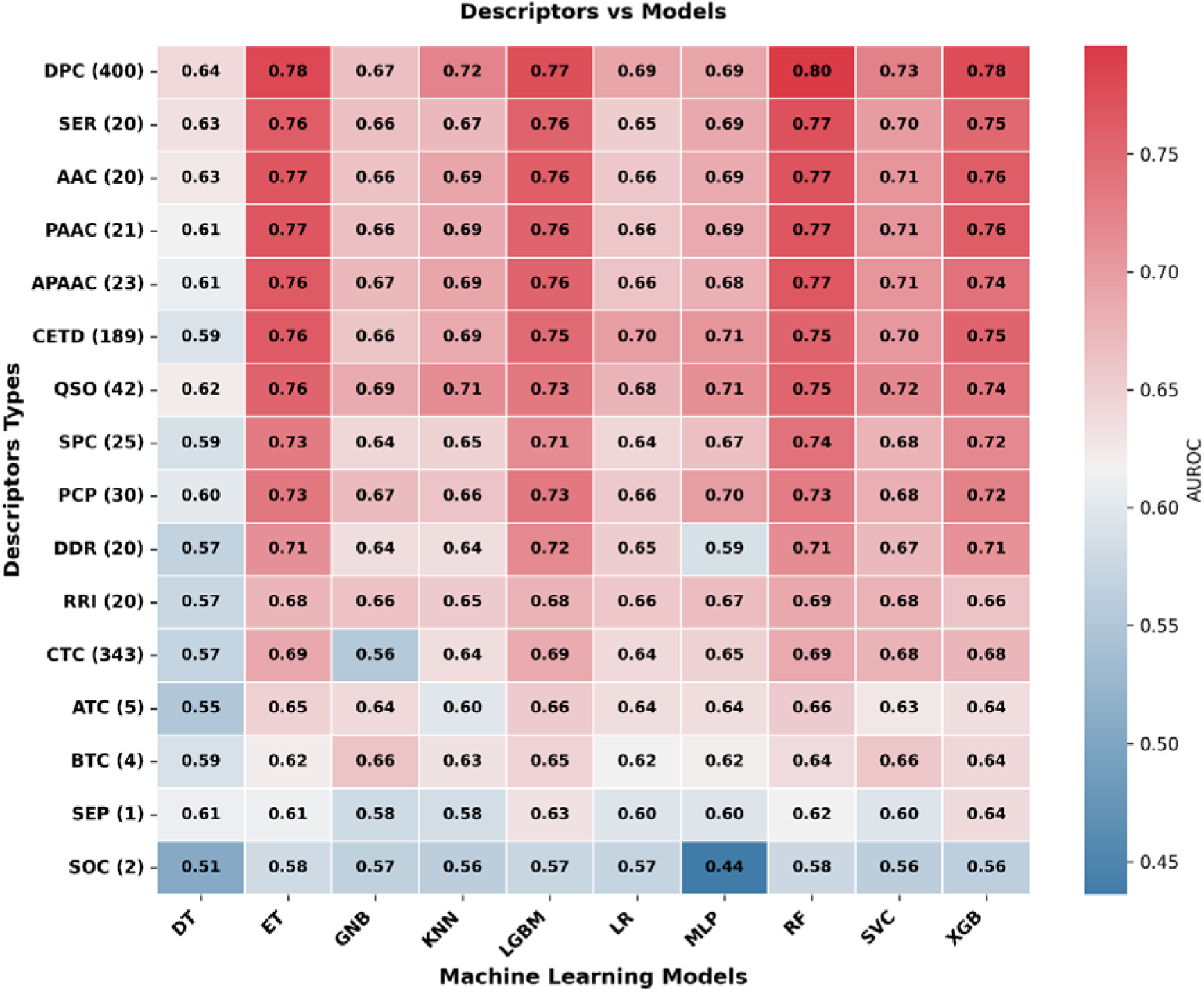
The AUROC of different feature types on different classifiers on the independent validation dataset

### 3.4 Prediction results of multi-fusion features

To improve the performance of our models, we fused or combined the 16 types of features mentioned in Figure 6 for ALL_COMB. The feature vectors matrix produced by multi-feature fusion methods consists of 1165 features. ALL_COMB features also performed well on both training dataset and the independent validation datasets using ET with an AUROC of 0.80 and an MCC of 0.45 on both datasets, as shown in Table 2. In our analysis, it was observed that the performance of ET, RF, XGB, and LGBM was almost similar.

**Table 2.** The performance of ML-based models developed using combined features on the independent validation dataset.

|  | **Independent Validation Dataset** |  |  |  |  |  |
| **Model** | **Sens (%)** | **Spec (%)** | **Acc (%)** | **AUROC** | **F1** | **MCC** |
|---|---|---|---|---|---|---|
| **ET** | 72.75 | 71.76 | 72.26 | 0.80 | 0.73 | 0.45 |
| **RF** | 71.54 | 68.76 | 70.16 | 0.79 | 0.71 | 0.40 |
| **LGBM** | 70.87 | 70.12 | 70.50 | 0.79 | 0.71 | 0.41 |
| **XGB** | 68.99 | 70.81 | 69.89 | 0.78 | 0.70 | 0.40 |
| **LR** | 62.69 | 69.30 | 65.97 | 0.73 | 0.65 | 0.32 |
| **SVC** | 66.71 | 69.03 | 67.86 | 0.73 | 0.68 | 0.36 |
| **KN** | 66.17 | 64.39 | 65.29 | 0.72 | 0.66 | 0.31 |
| **MLP** | 28.19 | 89.36 | 58.53 | 0.71 | 0.41 | 0.22 |
| **DT** | 63.36 | 63.44 | 63.40 | 0.68 | 0.64 | 0.27 |
| **GNB** | 61.88 | 64.67 | 63.26 | 0.67 | 0.63 | 0.27 |

#Sens, Sensitivity; Spec, Specificity; Acc, Accuracy; AUROC, Area Under Receiver Operating Curve; MCC, Matthews correlation coefficient; RF, Random Forest; LR, Logistic Regression; XGB, XGBoost; KNs, k-nearest neighbors; GNB, Gaussian Naive Bayes; ET, Extra-Trees Classification; MLP, Multi-layer Perceptron classifier; LGBM, Light Gradient Boosting Machine; SVC, Support Vector Classifier; DT, Decision Tree

### 3.5 Performance evaluation of selected feature descriptors

#### 3.5.1 Feature selection on hybrid features

To determine the most crucial features from hybrid features for predicting allergen, we initially use the mRMR feature selection technique to extract feature set matrices of sizes 100, 200, 250, 300, 400, and 800, and evaluated using the minimum reliability and maximum significance approach, with model performance assessed using the ET, RF, XGB, and LGBM classifier as in mentioned above section. To further optimize the feature sets, we have performed feature reduction on the ALL_COMP features using two L1-regularized approaches: SVC-L1 and Lasso-L1. Using the SVCL1 with three different regularization strengths (C =0.001, 0.01, and 0.1), the feature set is reduced to 31, 273, and 652 features, respectively. Similarly, Lasso L1 regularization with λ values of 0.1, 0.01, and 0.001 selected 19, 143, and 527 features, respectively. Afterwards, prediction models were developed using different ML algorithms. As shown in Figure 7, the SVCL1 method with C = 0.01, resulting in a 273 feature subset, achieved the improved AUROC and MCC (0.81 and 0.44, respectively) while maintaining a balanced sensitivity and specificity on the RF model. Notably, this performance was comparable to that of the best-performing DPC features based models. The detailed evaluation metrics for all models, including sensitivity, specificity, accuracy, MCC, and AUROC, are provided in Supplementary Table S5.

**Figure 7.**
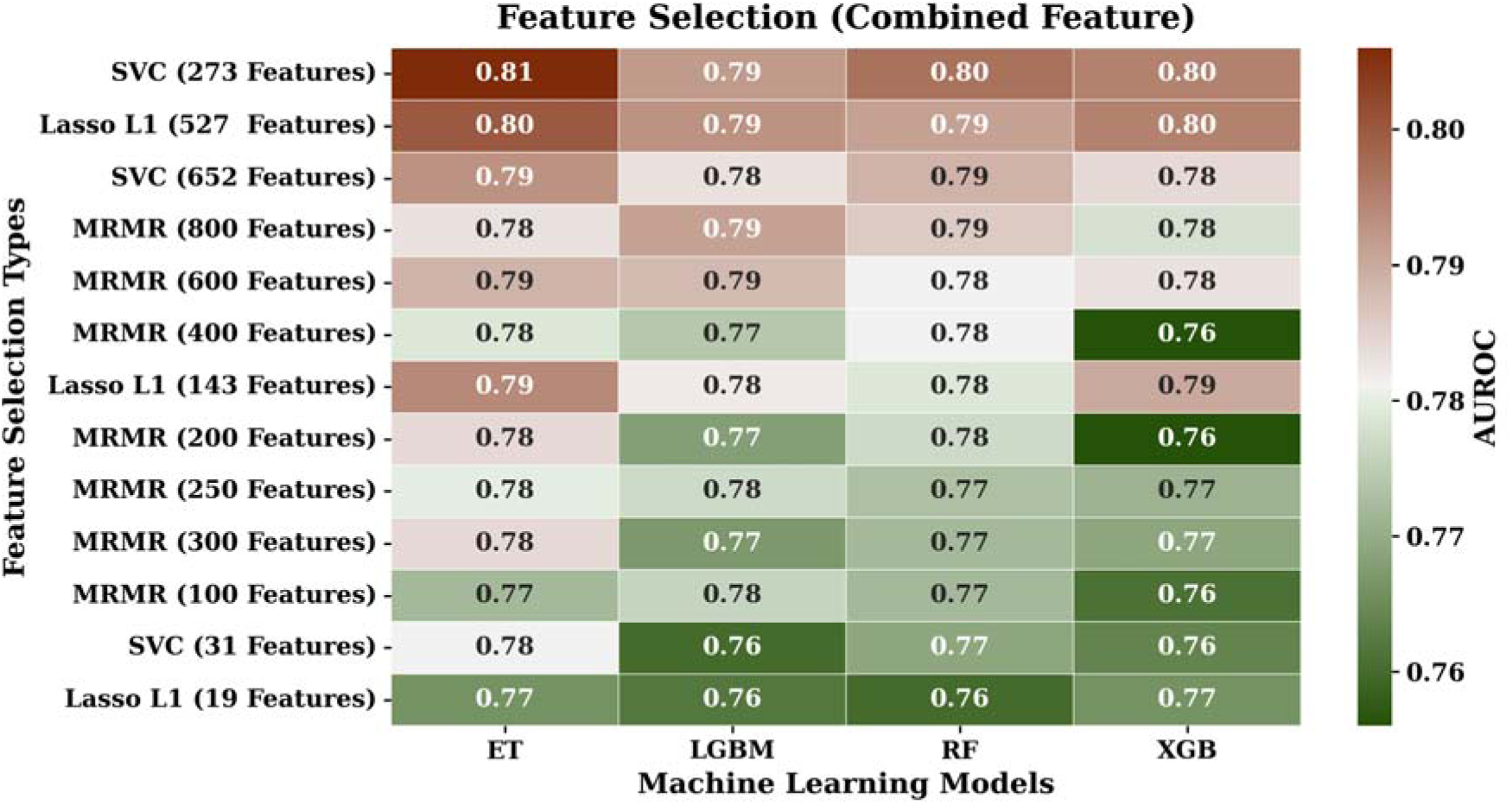
Performance of top classifiers on different feature sets (independent validation dataset) using mRMR, Lasso-L1, and SVC-L1 feature selection applied to hybrid features

#### 3.5.2 Feature Selection on DPC Features

As shown in Figure 6, the DPC descriptors (400 feature matrix) achieve the highest performance, with a maximum AUROC of 0.80 on the **independent** validation dataset. We further applied the above-mentioned feature selection techniques and calculated the performance on the top-performing ML classifiers, including ET, LGBM, RF, and XGB (shown in Figure 8). Overall results showed that the predictive performance improves with an increase in the number of features. While aggressive feature reduction using strong LASSO-L1 regularization (λ = 0.1, 4 features) or very low SVC-L1 regularization (C = 0.001, 15 features) led to a notable decline in AUROC and MCC. In particular, feature sets selected using mRMR (200 to 300 features), LassoL1 (λ = 0.001, 359 features), and SVC-L1 (C = 0.01, 243 features) achieved the most balanced performance across best classifiers, with independent validation AUROC values ranging from ∼0.79 to 0.80 and MCC values of up to ∼0.41–0.43. The detailed performance metrics, including sensitivity, specificity, accuracy, MCC, and AUROC, are provided in Supplementary Table S6.

**Figure 8.**
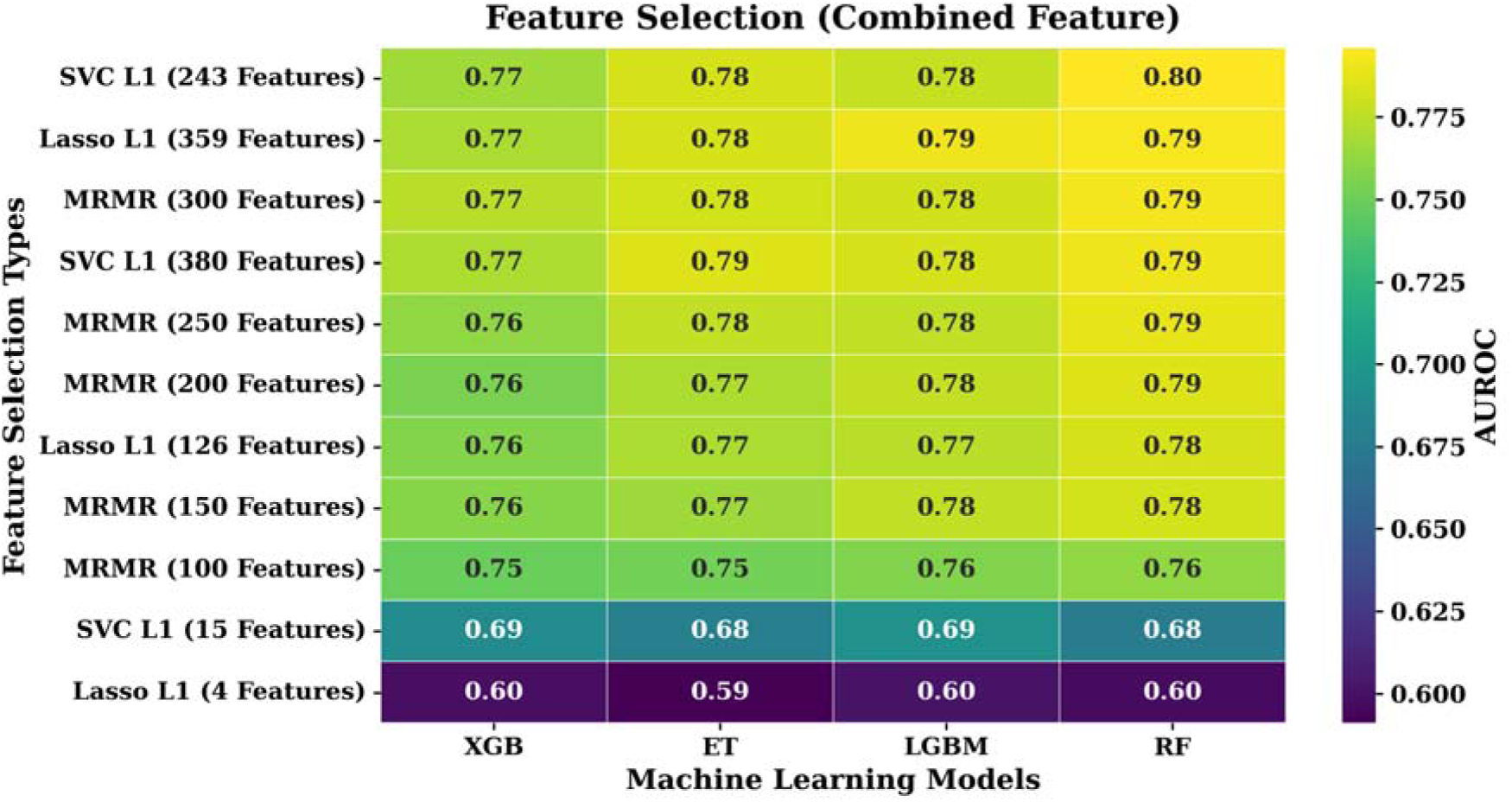
Performance of top classifiers on different feature sets (independent validation dataset) using mRMR, Lasso-L1, and SVC-L1 feature selection applied to DPC features

### 3.6 Performance of binary profile-based models

Binary profile representations of sequence patterns, where each pattern of length (N) is encoded as a feature vector of dimension (N*21), were used to develop classification models. Binary profiles were created for a number of window sizes, including fixed-length truncations (N = 4, 6, 8, 10, and 12) and variable-length sequences padded with a dummy residue (’X’) up to a maximum length of 50, in order to systematically evaluate the effect of pattern length on model performance. Supplementary Tables S7A-S7F provide additional evaluation metrics for various classifiers across these configurations, such as sensitivity, specificity, accuracy, MCC, and F1-score. In particular, Tables S7B-S7F correspond to fixed pattern lengths of 12, 10, 8, 6, and 4, respectively, while Table S7A summarizes results for the padded variable-length approach [N(X)]. Model performance varied with pattern length across all configurations, suggesting that predictive capability is influenced by both feature dimensionality and sequence context. On the independent validation dataset, the binary profiles corresponding to N8C8 had the highest AUROC of 0.73 among the tested configurations (Figure 9). With an AUROC of 0.75 on the independent validation dataset, the padded N(X) representation significantly enhanced performance (Figure 10).

**Figure 9.**
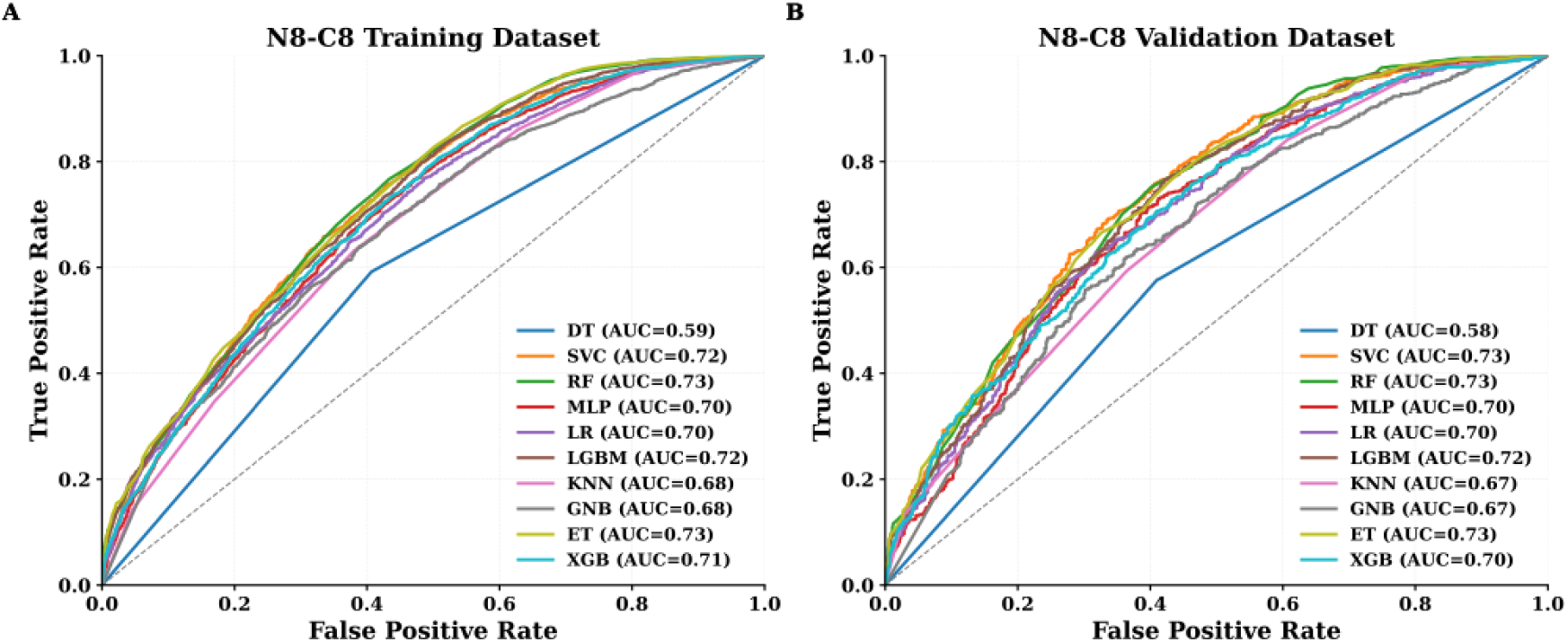
The AUROC curve showing the performance of N8-C8 sets of binary profile patterns

**Figure 10.**
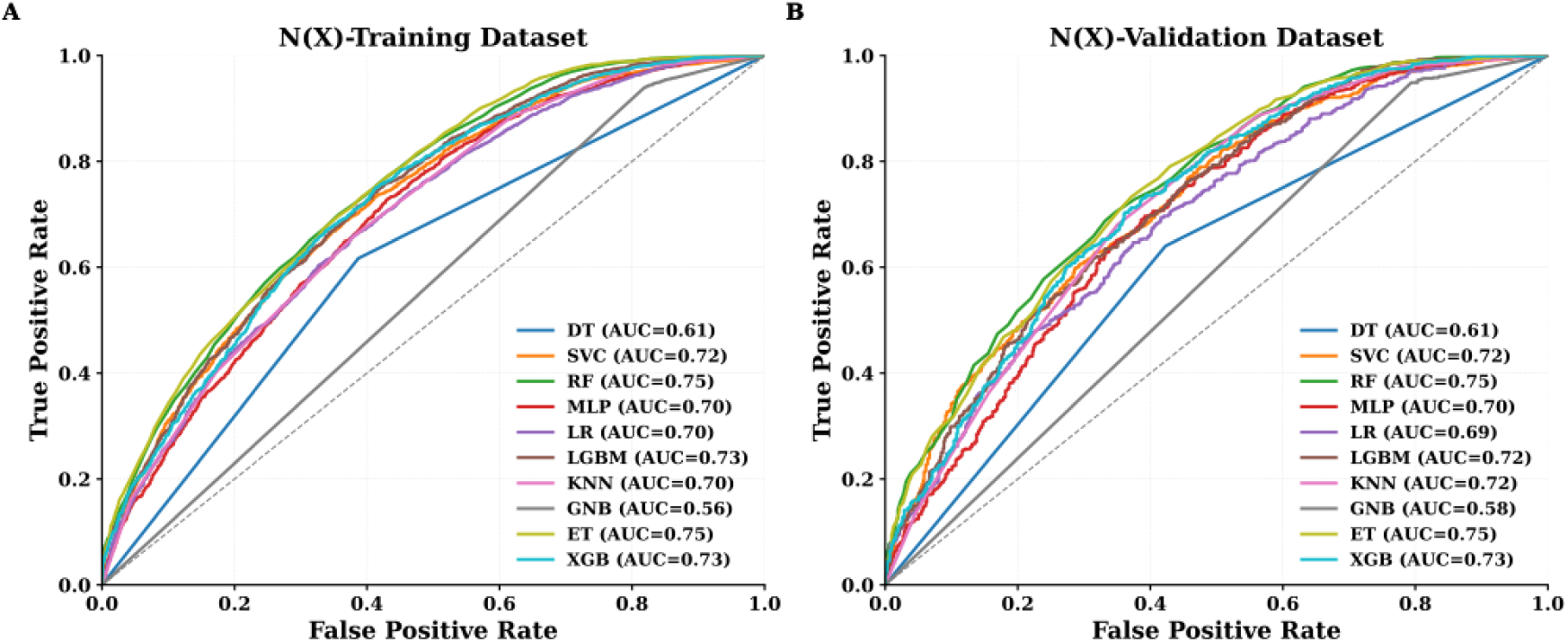
The AUROC curve showing the performance of N-terminal (X) padding of binary profile patterns

### 3.7 Performance on Large Language Models (LLMs)

#### 3.7.1 Protein language models

Further, we have evaluated the performance of large language models on the independent validation dataset by finetuning the model on the training dataset. As shown in Figure 11A, among the ESM models, ESM2-t33 achieved the best overall performance with a sensitivity of 68.45%, specificity of 67.25%, accuracy of 67.86%, and an AUROC of 0.76, corresponding to the highest MCC value of 0.36. PeptideBERT demonstrates a balanced behavior with a sensitivity of 67.38% and specificity of 61.53%, achieving an overall accuracy of 64.48%, an AUROC of 0.72, and an MCC of 0.29. ProtBert (epoch 3), on the other hand, showed the highest sensitivity (89.53%) but very low specificity (46.25%), leading to a balanced performance (Accuracy 68.06%, AUROC 0.74, MCC 0.40). The complete set of evaluation metrics, including sensitivity, specificity, accuracy, MCC, and AUROC, is presented in Supplementary Table S8A.

**Figure 11.**
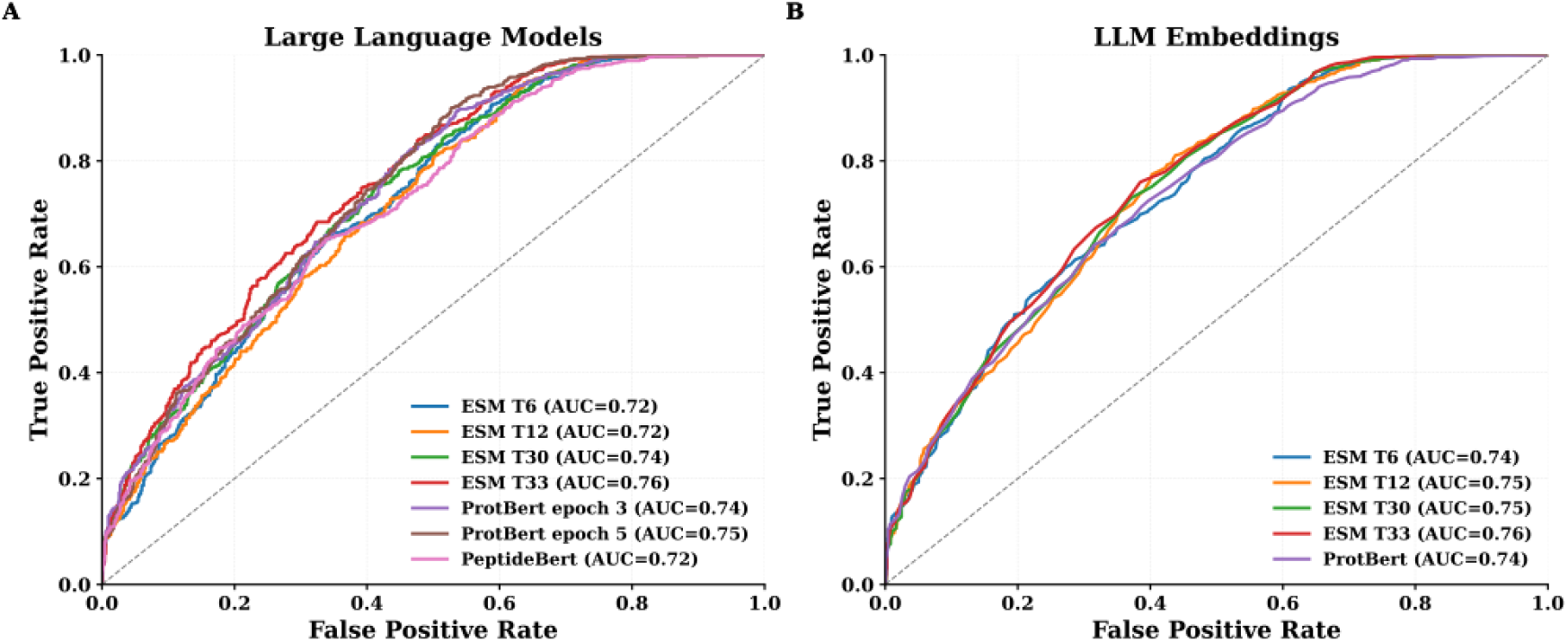
The AUROC curve performance of (A) LLMs, (B) ET classifier on the embeddings extracted using LLM on the independent validation dataset

#### 3.7.2 Embeddings from fine-tuned PLMs

To examine whether fine-tuning embeddings enhances predictive performance, we have extracted the embeddings (each protein is represented as a vector of fixed dimension) that can be derived via averaging the embeddings of individual residues (Iovino et al., 2023) and embeddings derived from a fine-tuned protein language model. We have developed ML models using different classifiers and calculated the performance shown in Figure 11B. It was observed that the ET classifier achieved the highest AUROC of 0.76 on the ESM2-t33 embeddings on the independent validation dataset. The detailed evaluation metrics, including sensitivity, specificity, accuracy, MCC, and AUROC, are provided in Supplementary Table S8B. While larger ESM2 models, such as ESM-2 3B or 15B, may require significantly more memory and training time, this becomes impractical for large-scale experiments.

### 3.8 Quantum SVM

Although QSVMs have gained attention as quantum-enhanced extensions of classical SVMs, their practical utility for allergenic peptide prediction remains unclear. Therefore, we performed an exploratory comparison between QSVM and classical machine learning models (Zaman et al., 2023). However, their practical advantages remain constrained by current limitations in quantum hardware and algorithmic scalability (Tomar et al., 2025). To evaluate their applicability, we compared QSVM with classical machine learning models using amino acid composition (AAC) features generated via Pfeature. Among the evaluated models, Random Forest (RF) achieved the best performance on the independent validation dataset, with an AUROC of 0.77 and MCC of 0.36. In contrast, QSVM performance improved with increasing qubits but reached a maximum AUROC of 0.66 and MCC of 0.31 at 14 qubits (Table 3). These results indicate that, despite their theoretical potential, QSVMs currently underperform compared to classical ensemble methods in allergen prediction. Practical challenges, including limited quantum hardware capacity, noise, and high error rates, further restrict their applicability. Consequently, the superiority of QSVM over classical approaches in real-world bioinformatics tasks remains uncertain (Houssein et al., 2022).

**Table 3.** Performance of comparison of QSVM with classical ML classifiers on composition-based features.

| **Model** | **Training Dataset** |  |  |  |  |  |
|  | **Sens (%)** | **Spec (%)** | **Acc(%)** | **AUROC** | **F1** | **MCC** |
|---|---|---|---|---|---|---|
| **QSVM** | 76.47 | 73.38 | 74.93 | 0.75 | 0.75 | 0.50 |
| **RF** | 69.96 | 71.53 | 70.75 | 0.79 | 0.71 | 0.42 |
| **SVC** | 66.77 | 65.69 | 66.23 | 0.72 | 0.66 | 0.33 |
|  | **Independent Validation Dataset** |  |  |  |  |  |
| **QSVM** | 68.34 | 63.06 | 65.7 | 0.66 | 0.67 | 0.31 |
| **RF** | 67.92 | 68.35 | 68.13 | 0.77 | 0.68 | 0.36 |
| **SVC** | 64.83 | 63.85 | 64.34 | 0.71 | 0.65 | 0.29 |

#Sens, Sensitivity; Spec, Specificity; Acc, Accuracy; AUROC, Area Under Receiver Operating Curve; MCC, Matthews correlation coefficient; RF, Random Forest; SVC, Support Vector Classifier; DT, Decision Tree

### 3.9 Motif Analysis

Motif analysis was performed using established tools MEME-MAST and MERCI, to identify characteristic sequence patterns associated with allergen and non-allergen peptides. Motifs were derived from the training dataset and subsequently scanned against the independent validation dataset to evaluate their occurrence and relevance. The top 10 motifs with minimum site occurrences of 10 and 5 are presented in Supplementary Figures S2 and S3, respectively. In addition to MEME-MAST, MERCI-based analysis further identified discriminatory motifs, contributing additional coverage of allergen and non-allergen-specific patterns. The combined analysis using MERCI and MEME-MAST enhanced motif detection performance, which was further integrated with the best-performing SVC (0.01) selected feature set for ensemble prediction. MEME-MAST-based motif analysis achieved its best performance with 10 motifs and 10 site occurrences, resulting in an AUC of 0.80 and MCC of 0.43. Similarly, MERCI-based analysis (Koolman classification) showed optimal performance with 500 motifs and 20 site occurrences, yielding an AUC of 0.81 and MCC of 0.45. Detailed motif coverage, hits, and their corresponding machine learning prediction scores for ensemble results are provided in Supplementary Table S9. In addition, MERCI-based analysis identified a set of class-specific motifs that were exclusively present in allergenic peptides and entirely absent from non-allergenic peptides, underscoring their strong discriminatory potential. The ten most frequent allergen-specific motifs are summarised in Table 4. Notably, the recovered motifs were markedly enriched in proline (P) and glutamine (Q) residues. Interestingly, findings by Tanabe et al. (Tanabe et al., 1996) identified a proline- and glutamine rich motif as a major IgE-binding epitope in wheat allergens, highlighting the potential role of Q- and P-rich regions in allergen recognition.

**Table 4.** Top 10 allergen-specific motifs identified by MERCI analysis, with their occurrence counts in allergenic (positive) and non-allergenic (negative) peptides.

| **Motif** | **Allergenic (Count)** | **Non-allergenic (Count)** |
|---|---|---|
| PFPQP | 72 | 0 |
| QPFPQP | 68 | 0 |
| PEQP | 63 | 0 |
| PFPQPQ | 46 | 0 |
| QPFPQPQ | 44 | 0 |
| QQPFPQP | 45 | 0 |
| QPEQ | 58 | 0 |
| PFPQPQQ | 35 | 0 |
| IPQQ | 38 | 0 |
| QPFPQPQQ | 33 | 0 |

### 3.10 Similarity Search

BLASTp analysis across varying E-value thresholds (10^-6^ to 1) demonstrated a steady increase in overall sequence coverage with relaxed stringency. Both positive and negative coverage exhibited an increasing trend. As the E-value increased, the number of correctly identified sequences improved; however, this was accompanied by a simultaneous rise in misclassifications. These findings indicate that while relaxed thresholds enhance coverage, they also reduce prediction reliability, highlighting the importance of selecting an optimal E-value for balanced performance. The detailed BLASTp coverage across different E-values is presented in Table 5. Furthermore, these results were integrated with the best-performing SVC (0.01) selected-feature ML score for ensemble prediction. At the optimal E-value of 10^-6^, BLASTp achieved an AUROC of 0.79 and MCC of 0.43, which is comparable to the standalone best-performing ML model, indicating that the inclusion of BLAST-based features did not lead to further improvement in predictive performance. The corresponding machine learning prediction scores are provided in Supplementary Table S10.

**Table 5.**
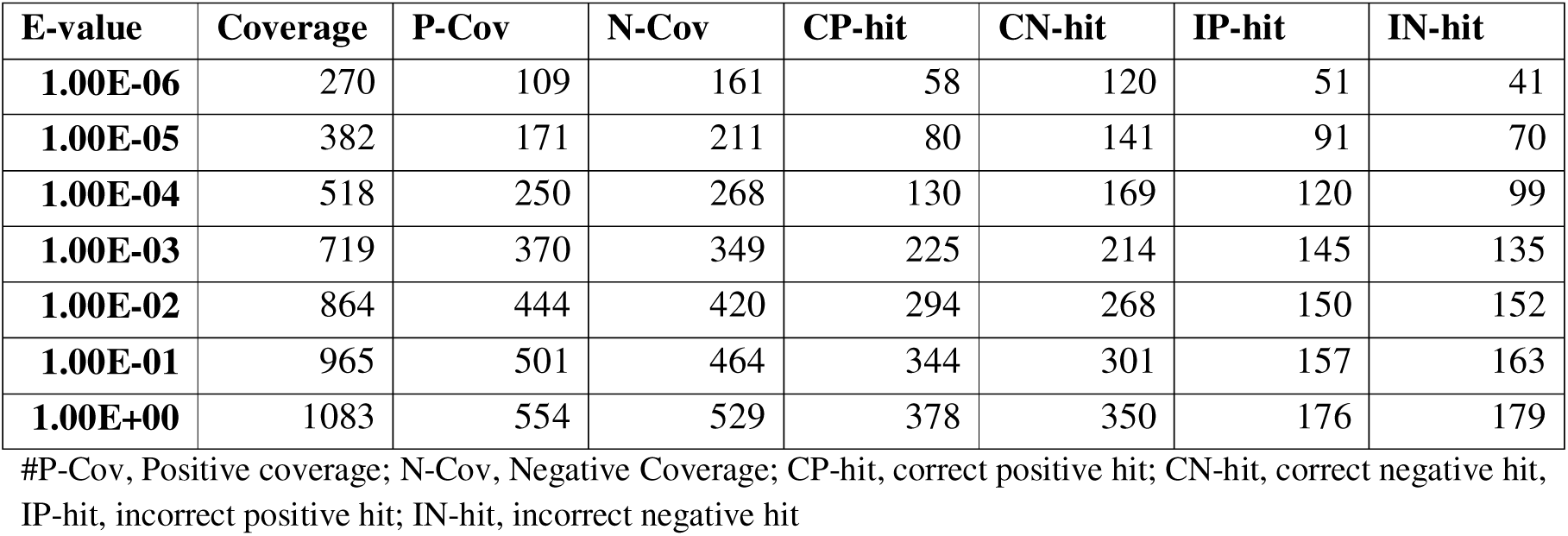
The BLAST coverage across different E-values thresholds on the independent validation dataset.

### 3.11 Final Model

Among all evaluated feature representations and classifiers, the feature subset selected using SVC-L1 (C=0.01) provided the best balance between predictive performance and feature dimensionality. This approach reduced the original ALL_COMB feature space from 1,165 features to 273 features while maintaining strong predictive performance. Therefore, this feature set was selected for the final prediction model. The performance of different classifiers developed using these selected features is presented in Table 6. Among them, the Extra Tress (ET) classifier achieved the best overall performance with an AUROC of 0.81 and an MCC of 0.44 on the independent validation dataset while maintain balanced sensitivity and specificity. Other classifiers including RF, XGB, and LGBM, also showed comparable performance, highlighting the robustness of the selected feature representation. To assess the robustness and generalizability of the final model, five-fold stratified cross-validation was performed on the training dataset. The ET classifier demonstrated consistent performance across all the folds, achieving a mean AUROC of 0.81 ± 0.01, and MCC of 0.44 ± 0.02 (shown in Table 7) on the training folds, while maintaining similar performance on the validation folds (AUROC = 0.81 ± 0.00; MCC = 0.43 ± 0.01).

**Table 6.**
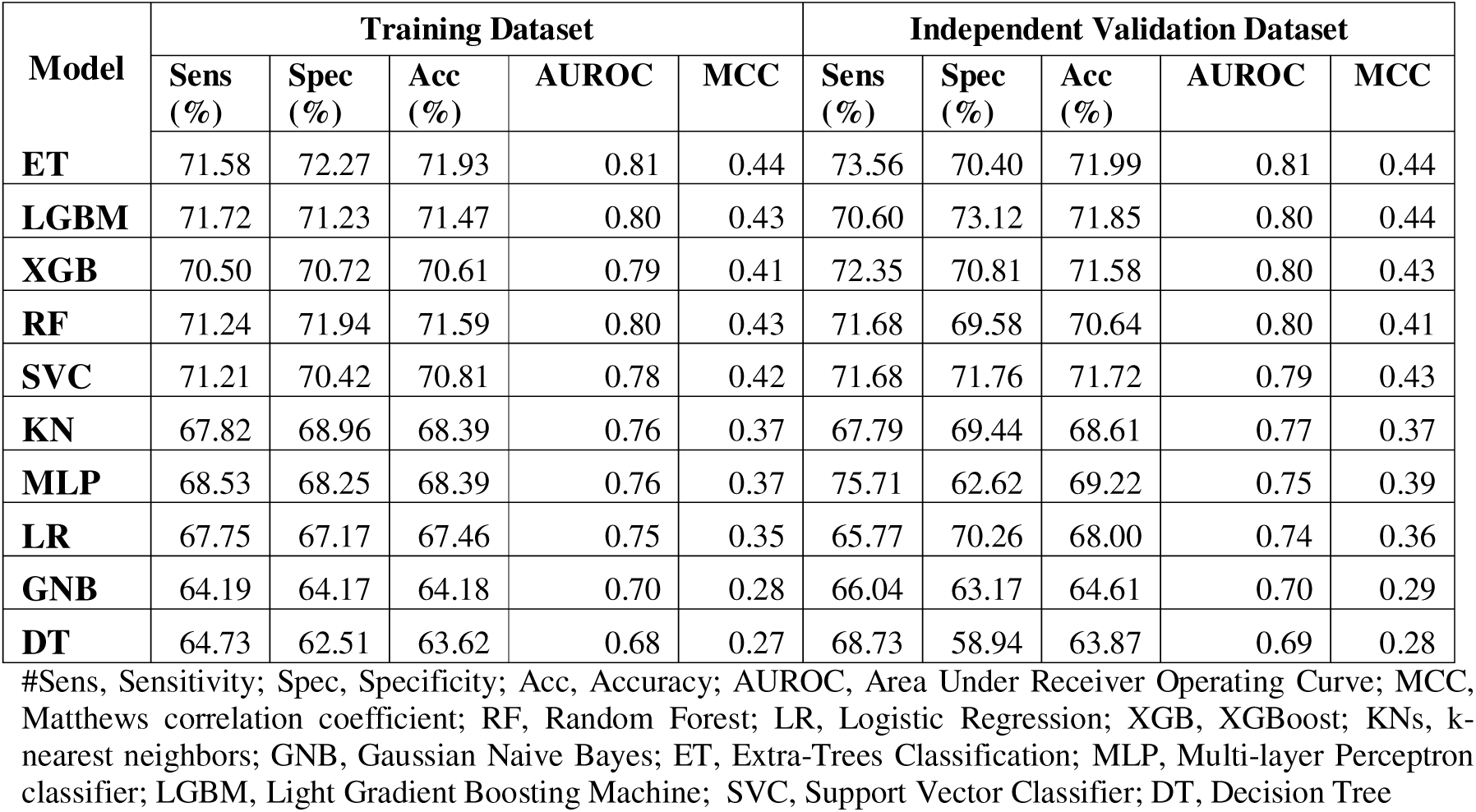
The complete performance of different classifiers on the SVCL1 (C 0.01) features.

**Table 7.**
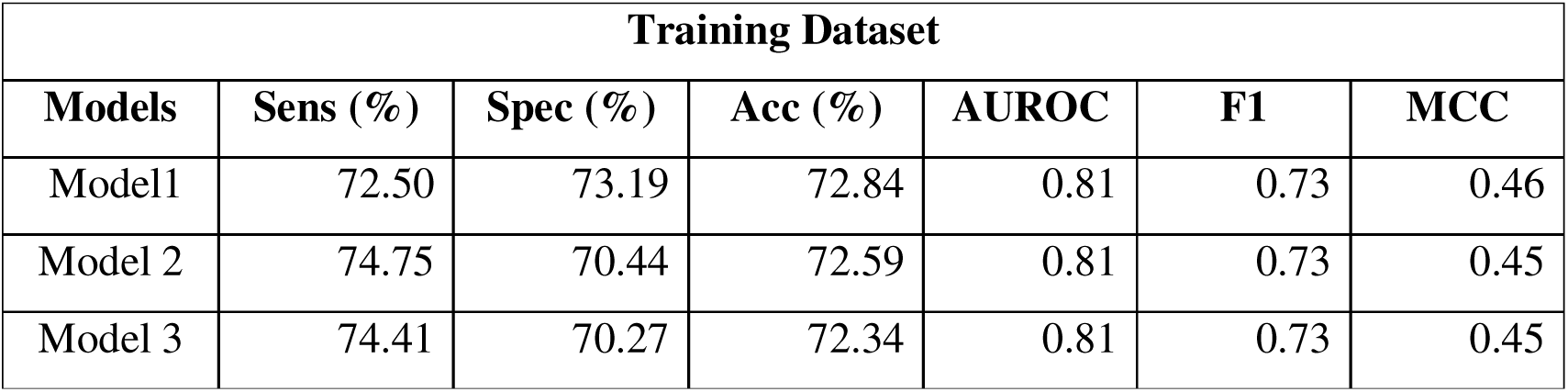
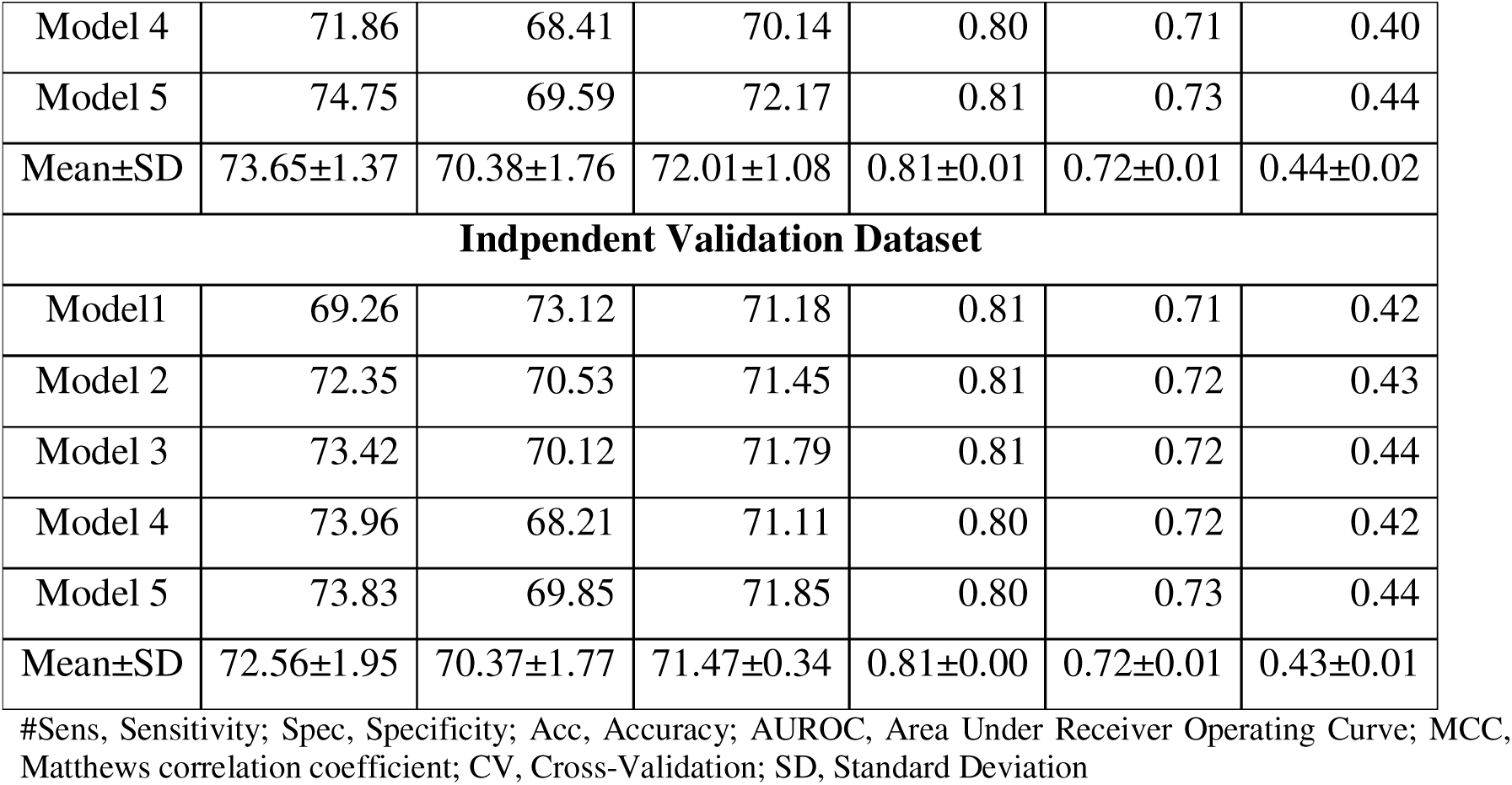
Per-fold performance of the Extra Trees (ET) classifier on SVC-L1 selected features using 5-fold stratified cross-validation.

| **Training Dataset** |  |  |  |  |  |  |
| **Models** | **Sens (%)** | **Spec (%)** | **Acc (%)** | **AUROC** | **F1** | **MCC** |
|---|---|---|---|---|---|---|
| Model1 | 72.50 | 73.19 | 72.84 | 0.81 | 0.73 | 0.46 |
| Model 2 | 74.75 | 70.44 | 72.59 | 0.81 | 0.73 | 0.45 |
| Model 3 | 74.41 | 70.27 | 72.34 | 0.81 | 0.73 | 0.45 |
| Model 4 | 71.86 | 68.41 | 70.14 | 0.80 | 0.71 | 0.40 |
| Model 5 | 74.75 | 69.59 | 72.17 | 0.81 | 0.73 | 0.44 |
| Mean±SD | 73.65±1.37 | 70.38±1.76 | 72.01±1.08 | 0.81±0.01 | 0.72±0.01 | 0.44±0.02 |
| **Indpendent Validation Dataset** |  |  |  |  |  |  |
| Model1 | 69.26 | 73.12 | 71.18 | 0.81 | 0.71 | 0.42 |
| Model 2 | 72.35 | 70.53 | 71.45 | 0.81 | 0.72 | 0.43 |
| Model 3 | 73.42 | 70.12 | 71.79 | 0.81 | 0.72 | 0.44 |
| Model 4 | 73.96 | 68.21 | 71.11 | 0.80 | 0.72 | 0.42 |
| Model 5 | 73.83 | 69.85 | 71.85 | 0.80 | 0.73 | 0.44 |
| Mean±SD | 72.56±1.95 | 70.37±1.77 | 71.47±0.34 | 0.81±0.00 | 0.72±0.01 | 0.43±0.01 |

#Sens, Sensitivity; Spec, Specificity; Acc, Accuracy; AUROC, Area Under Receiver Operating Curve; MCC, Matthews correlation coefficient; CV, Cross-Validation; SD, Standard Deviation

To further improve model interpretability, SHAP (SHapley Additive exPlanations) (Lundberg et al., 2018) analysis was performance on the final ET classifier. Figure 12 presents the top 10 most influential features ranked according to their mean absolute SHAP values, while the complete list of selected features is provided in Supplementary Table S11. The SHAP analysis identified several composition-based and sequence derived descriptors that contributed substantially to model predictions, providing biological insight into the sequence characteristics associated with allergenic peptides. These findings demonstrate that the final model is not only predictive but also interpretable, enabling the identification of key features influencing allergenic peptide classification.

**Figure 12.**
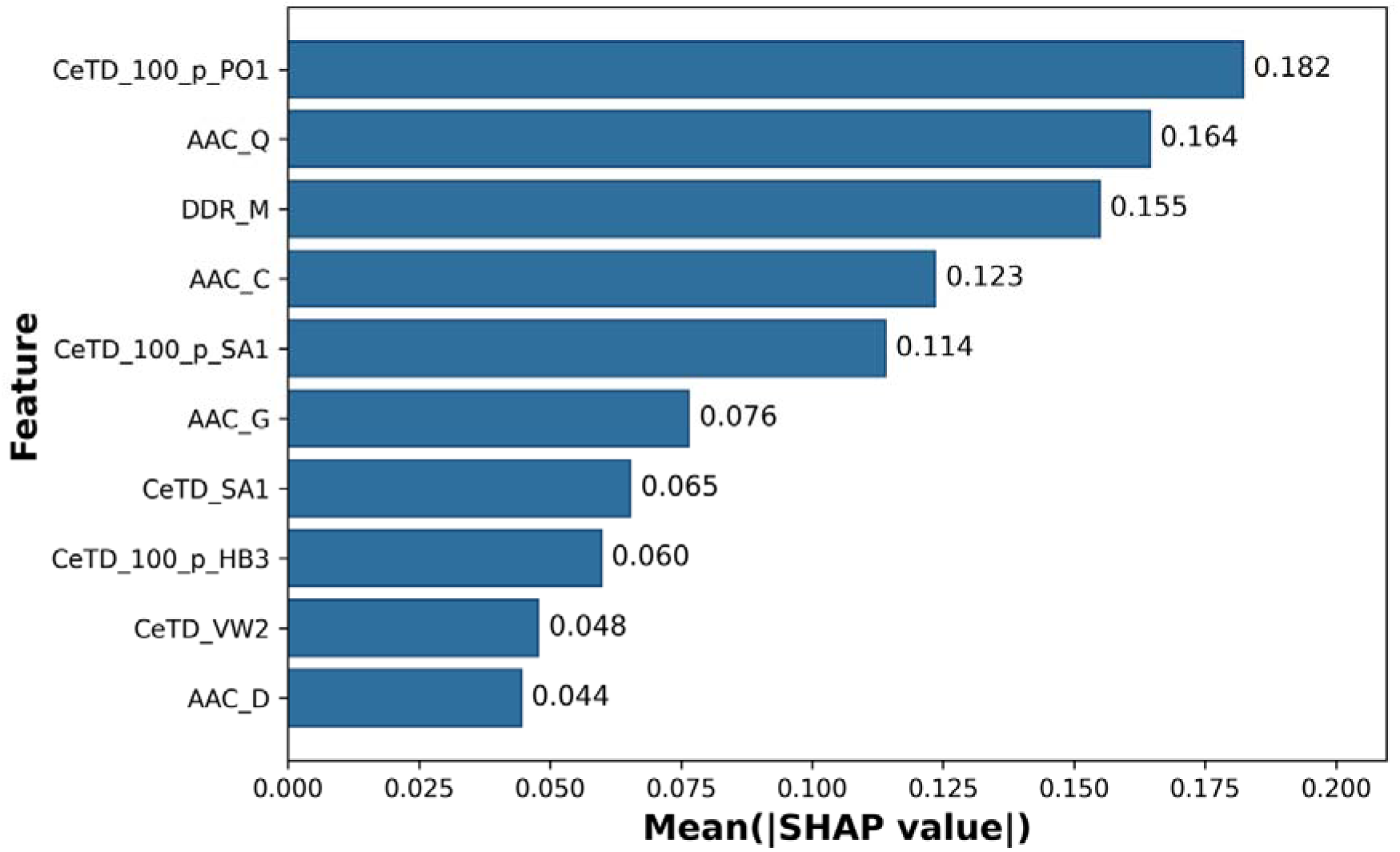
Top 10 features ranked by mean absolute SHAP value from the SHAP

### 3.12 Benchmarking

We compared our method with available existing allergen prediction methods to benchmark performance on the independent validation dataset (Table 8). The pLM4Alg (2024) models demonstrated moderate performance compared with existing approaches, achieving accuracies between 66.31% to 67.79% and AUROC values of 0.73 to 0.75. Among these, pLM4Alg_1280 achieved an AUROC of 0.75 but remained below balanced performance. The available methods showed weaker and less balanced performance. AllerTop v.2 (2014) and ProAll-D (2022) achieved an AUROC of 0.57 and 0.54, respectively with low MCC values (0.14 and 0.07). Meanwhile, AlgPred2 (2021) and AlgPred (2006) achieved a high specificity (83.89% and 88.19%) and low sensitivity (23.46% and 23.87%), with AUROC (0.54 and 0.52) and MCC (0.09 and 0.16). This underscores the need for more robust strategies for peptide prediction that demonstrate more balanced predictive performances.

**Table 8.** The comparison of available methods on the independent validation dataset.

| **Method** | **Independent Validation Dataset** |  |  |  |  |  |
|  | **Year** | **Sens (%)** | **Spec (%)** | **Acc (%)** | **AUROC** | **MCC** |
|---|---|---|---|---|---|---|
| **PLM4Alg_1280** | 2024 | 77.72 | 57.71 | 67.79 | 0.75 | 0.36 |
| **PLM4Alg_640** | 2024 | 69.93 | 65.48 | 67.73 | 0.74 | 0.35 |
| **PLM4Alg_480** | 2024 | 74.63 | 59.07 | 66.91 | 0.73 | 0.34 |
| **pLM4Alg_320** | 2024 | 70.20 | 62.35 | 66.31 | 0.73 | 0.33 |
| **ProAll-D** | 2022 | 63.62 | 43.66 | 53.72 | 0.54 | 0.07 |
| **AlgPred2** | 2021 | 83.89 | 23.46 | 53.92 | 0.54 | 0.09 |
| **AllerTop v.2** | 2014 | 60.00 | 53.47 | 56.76 | 0.57 | 0.14 |
| **AlgPred** | 2006 | 88.19 | 23.87 | 56.29 | 0.52 | 0.16 |

#Sens, Sensitivity; Spec, Specificity; Acc, Accuracy; AUROC, Area Under Receiver Operating Curve; MCC, Matthews correlation coefficient;

### 3.13 Limitations

Currently, available allergens prediction methods that is considered for safety evaluations majorly focuses on the whole protein based analysis, which present significant limitations. These methods do not explicitly evaluate discrete IgE-binding epitope or allergenic peptides. Therefore, an efficient machine learning method, based on identifying a set of allergenic peptides is the need of the hour. In this study we have a prediction method for the identification of allergenic and non-allergenic peptides. However, this study has certain limitations. First, the negative dataset was less rigorously curated than the positive dataset. Although, a portion of non-allergenic peptides were obtained from experimentally validated negative epitopes from IEDB and previously published datasets, remaining portion of the negative set consisted of Swiss-Prot derived peptides that were assumed non-allergenic based on the absence of allergen annotations. Second, potential sequence overlap between the training datasets of previously published allergen prediction methods and our independent validation. We did not perform a rigorous assessment of data overlap for the existing methods, primarily because their performance was already substantially lower than that of our method. Finally, the study lacks of a completely independent external validation dataset derived from separate experimental studies or platforms, primarily due to the limited availability of well-characterized allergenic and non-allergenic peptide data. Future studies incorporating more rigorously curated negative datasets and independent external validation cohorts will further strengthen the robustness and generalizability of the proposed method.

## 4. Implementation of the web server

To facilitate accessibility, we developed a user-friendly web server, AlgPred3 (https://webs.iiitd.edu.in/raghava/algpred3), for the prediction of allergenic peptides. The platform integrates four modules: (i) Prediction, (ii) Design, (iii) Protein Scan, and (iv) Motif. The Prediction module accepts protein sequences in FASTA format and classifies allergenic and non-allergenic peptides using an Extra Trees (ET) model based on SVC-L1-selected features. Users can submit single or multiple sequences and obtain prediction scores along with allergenic/non-allergenic peptide classification. For each sequence, the ET model returns a prediction score between 0 and 1. By default, a threshold of 0.52 was selected, where peptides with scores greater than or equal to 0.52 is predicted to be allergenic, whereas ppetides with scores below 0.52 are predicted to be non-allergenic. Users can also adjust the prediction threshold to support different application requirements. The Design module generates the all possible mutant of the sequences, allowing users to identify mutations that may alter allergenic potential. The Protein Scan helps in identifying the allergenic regions within larger protein sequence. The Motif Scan module searches submitted sequences against allergenic motifs identified using MEME-MAST and MERCI analysis, providing additional functional insights. The web server provide downloadable results, and allows users to adjust prediction thresholds for customized analysis. The platform has been optimized for compatibility with all major web browsers and operating systems and is accessible from desktops, laptops, and smartphones, through a responsive web interface. To promote reproducibility, transperacy, and large-scale offline analysis, standalone and command-line version of AlgPred3 are available through PyPI package and GitHub, improving its reproducibility and usability.

## 5. Discussion and conclusion

Due to the limitations of experimental methods, which are time-consuming, labor-intensive, and not scalable to large datasets, the accurate identification of allergenic peptides remains to be a major immunoinformatic challenge (Liu et al., 2023; Yu et al., 2025). Consequently, computational approaches have emerged as a valuable tool for rapid and cost-effective allergen prediction. However, most existing focus on whole-protein allergen classification and do not specifically address peptide-level allergen prediction, limiting their applicability in peptide therapeutics and epitope-focused allergen assessment. In this study, we developed a machine learning-based framework specifically designed for allergenic peptide prediction. To ensure reliable model development, a carefully curated and non-redundant dataset was created. Extensive feature engineering was performed using composition-based descriptors, binary profiles, and protein language model embeddings, while feature selection approaches including mRMR, Lasso-L1, and SVC-L1 were employed to reduce redundancy and improve model interpretability.

Our result demonstrates that the Extra Trees classifier combined with SVC-L1-selected features achieved the best overall performance, providing balanced sensitivity and specificity on the independent validation dataset. Although protein language models captured complex sequence patterns, their performance remained comparable to, but did not exceed, that of optimized classical machine learning models. Similarly, the exploratory QSVMs showed potential but were limited by current hardware constraints and did not outperform classical approaches. The compositional and positional analysis revealed that specific amino acids, particularly glutamine (Gln), proline (Pro), arginine (Arg), and glutamic acid (Glu), are enriched in allergenic peptides, providing biological insights into allergenicity determinants. These findings highlight the importance of integrating statistical, structural, and machine learning approaches for improved prediction. To enhance usability, AlgPred3 has been implemented as a web server (https://webs.iiitd.edu.in/raghava/algpred3/), along with standalone, GitHub, and PyPI package with modules for prediction, design, protein scanning, and motif analysis.

In conclusion, we provide a robust computational framework for allergenic peptide prediction. A limitation of the present study is the lack of completely external validation dataset derived from separate experimental studies or platforms, primarily due to the limited availability of well-characterized allergenic and non-allergenic peptide dataset. Therefore, further validation on independent datasets and experimental studies will be important to establish the broader generalizability of the method. AlgPred3 is expected to serve as a valuable resource for applications in food safety, vaccine design, therapeutic development, and protein engineering. Therefore, the framework should be considered as a screening and hypothesis-generating tool for identifying potentially allergenic peptides rather than a clinically validated decision-support platform.

## Authors’ contributions

GPSR and NK collected the dataset. NK processed the dataset. NK, NKM, and GPSR implemented the algorithms and developed the prediction models. NK, NKM, and GPSR analysed the results. PK and ASR developed the front-end and back-end of the web server. NK and NB drafted the manuscript, and NK, PK, NKM, NB, ASR, and GPSR contributed to writing and revising the manuscript. GPSR conceived and coordinated the project. All authors have read and approved the final manuscript.

## Acknowledgements

Authors are thankful to the University Grants Commission (UGC), Department of Bio-Technology (DBT), Council of Scientific & Industrial Research (CSIR), India, for fellowships and financial support, and the Department of Computational Biology, IIITD New Delhi for infrastructure and facilities. We would like to acknowledge that Figures were created using BioRender.com.

## Data Availability Statement

All the datasets used in this study are available at the “AlgPred3” web server, https://webs.iiitd.edu.in/raghava/algpred3/stand.html.

## Abbreviations

AAC: Amino Acid Composition
APAAC: Amphiphilic Pseudo Amino Acid Composition
ATC: Atomic Composition
AUROC: Area Under the Receiver Operating Characteristic Curve
BLAST: Basic Local Alignment Search Tool
BTC: Bond and Topological Composition
CeTD: Composition Enhanced Transition Distribution
CML: Classical Machine Learning
CTC: Composition Transition Composition
DDOR: Distance Distribution of Residues
DPC: Dipeptide Composition
ET: Extra Trees
FNN: Feedforward Neural Network
GNB: Gaussian Naive Bayes
KNN: k-Nearest Neighbors
LGBM: Light Gradient Boosting Machine
LR: Logistic Regression
MCC: Matthews Correlation Coefficient
ML: Machine Learning
MLP: Multi-Layer Perceptron
mRMR: Minimum Redundancy Maximum Relevance
PAAC: Pseudo Amino Acid Composition
PCP: Physicochemical Properties
PLM: Protein Language Model
QSVM: Quantum Support Vector Machine
QML: Quantum Machine Learning
RF: Random Forest
RRI: Residue Repeat Information
SER: Shannon Entropy of Residues
SOC: Sequence Order Coupling
SPC: Split Amino Acid Composition
SVC: Support Vector Classifier
TSL: Two-Sample Logo
XGB: Extreme Gradient Boosting

