## Supplementary File 2 for "AlgPred3: Prediction of Allergenic Peptides and Identification of Allergen-Specific Sequence Motifs"

**Mailing Address of Authors**

Nishant Kumar (NK): [nishantk@iiitd.ac.in](about:blank)	ORCID ID: <https://orcid.org/0000-0001-7781-9602>

Naman Kumar Mehta (NKM): [namanm@iiitd.ac.in](mailto:namanm@iiitd.ac.in) ORCID ID: <https://orcid.org/0009-0009-0244-2826>

Pankaj Kumar (PK): [pankajku@iiitd.ac.in](mailto:pankajku@iiitd.ac.in)	ORCID ID: <https://orcid.org/0009-0006-4744-6853>

Nisha Bajiya (NB): [nishab@iiitd.ac.in](mailto:nishab@iiitd.ac.in)	ORCID ID: <https://orcid.org/0000-0002-5075-5386>

Anand Singh Rathore (ASR): [anandr@iiitd.ac.in](mailto:anandr@iiitd.ac.in) ORCID ID: <https://orcid.org/0009-0004-8907-7174>

Gajendra P. S. Raghava (GPSR): [raghava@iiitd.ac.in](mailto:raghava@iiitd.ac.in) ORCID ID: <https://orcid.org/0000-0002-8902-2876>

***Corresponding Author**

Prof. Gajendra P. S. Raghava

Department of Computational Biology

Indraprastha Institute of Information Technology, Delhi

New Delhi, India - 110020

Phone: 011-26907444

Email: [raghava@iiitd.ac.in](mailto:raghava@iiitd.ac.in) Website: <http://webs.iiitd.edu.in/raghava/>

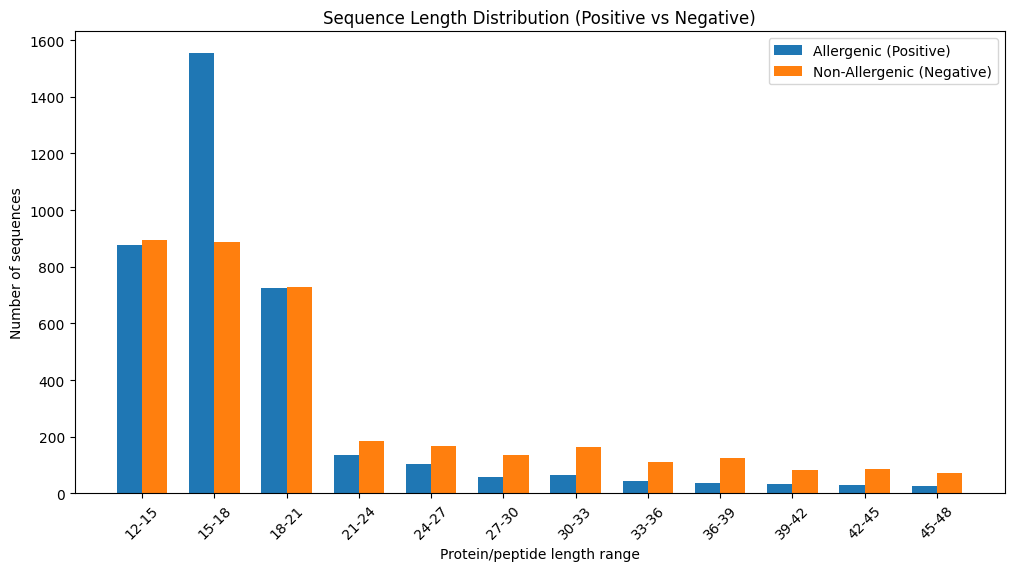

**Supplementary Figure S1: The length distribution of Allergenic vs non-Allergenic balanced peptide dataset.**

| 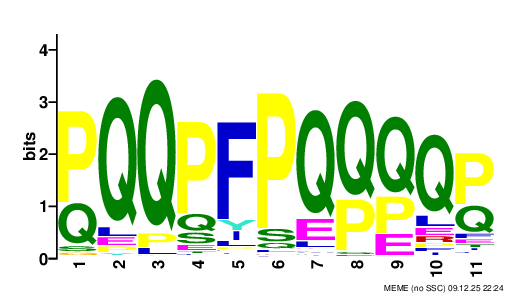 | 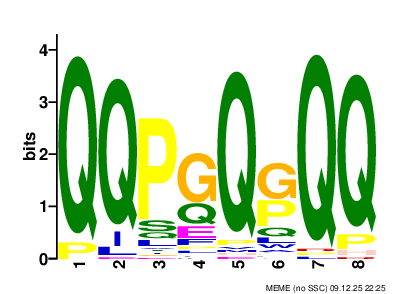 |
| --- | --- |
| 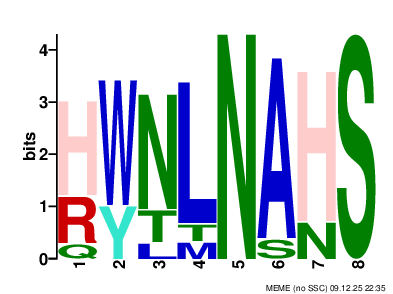 | 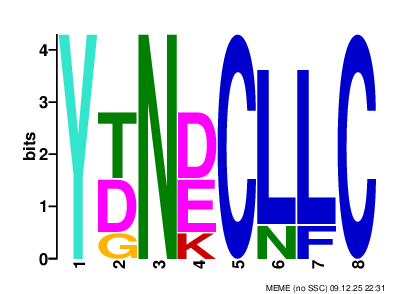 |
| 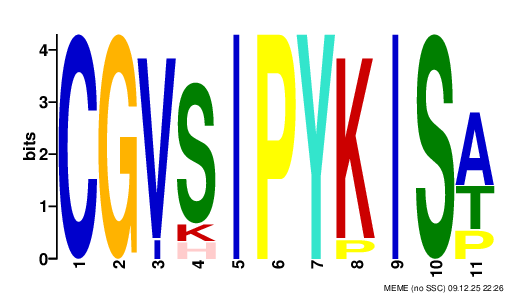 | 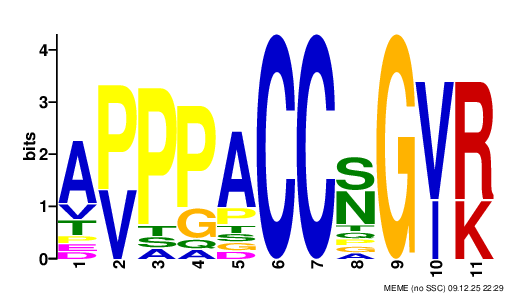 |
| 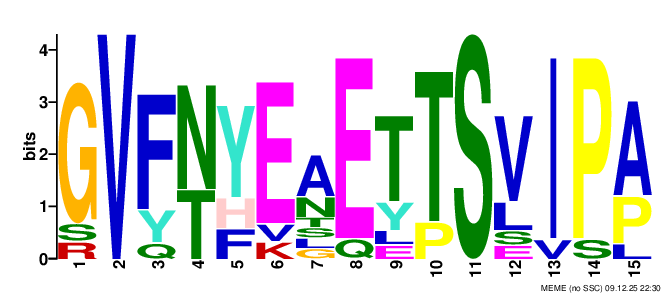 | 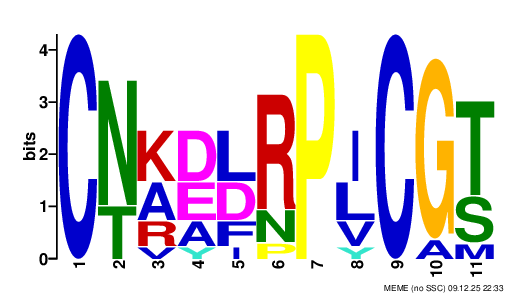 |
| 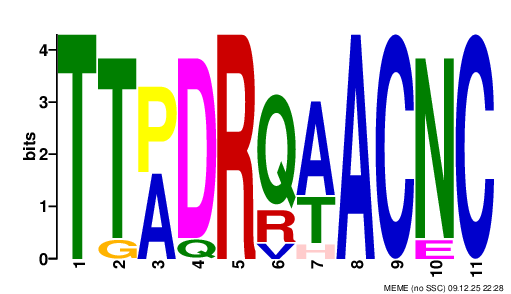 | 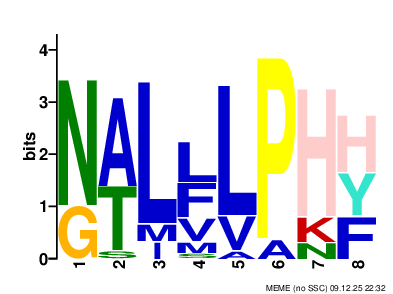 |

**Supplementary Figure S2: Ten discriminative motifs that were found in allergenic peptides with minimum number of sites 10**

| 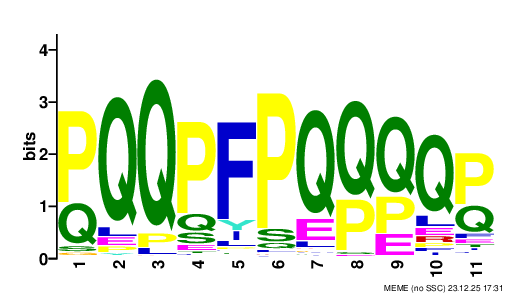 | 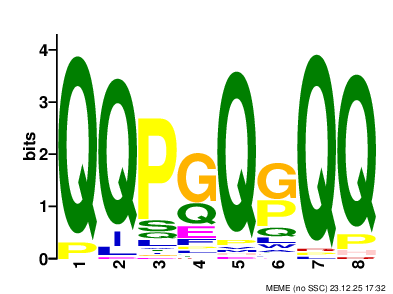 |
| --- | --- |
| 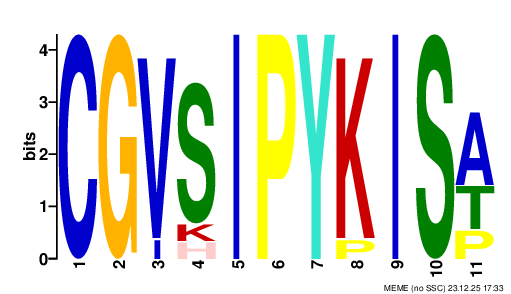 | 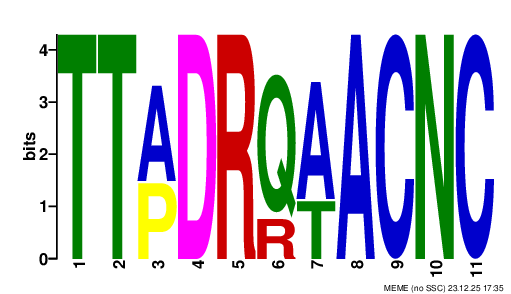 |
| 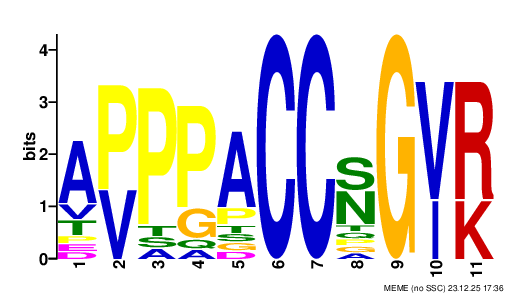 | 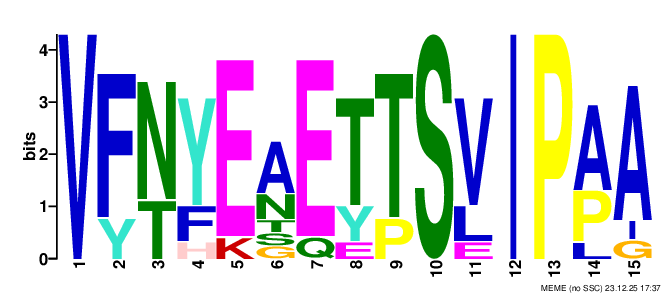 |
| 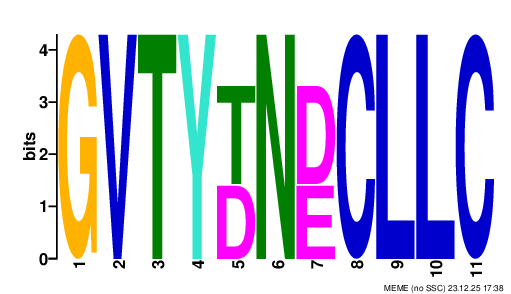 | 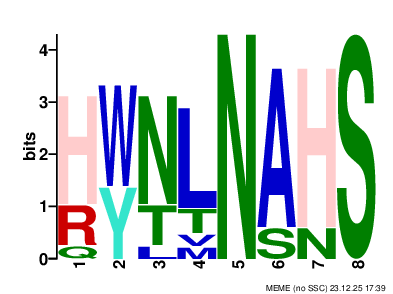 |
| 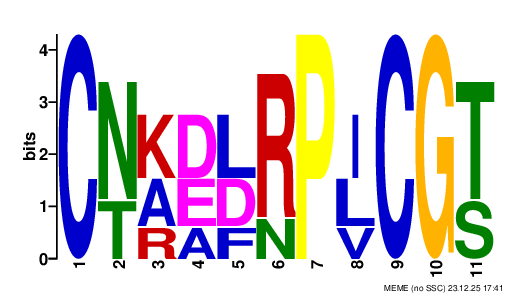 | 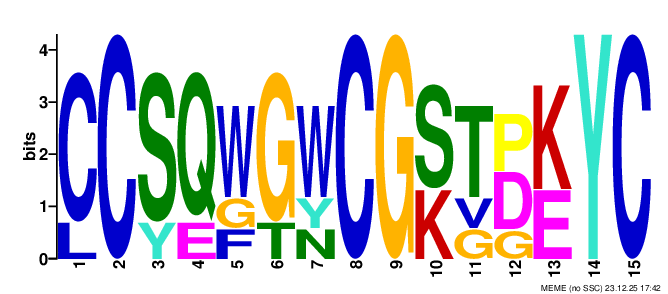 |

**Supplementary Figure S3: Ten discriminative motifs that were found in allergenic with minimum number of sites 5**
